# DNA origami design controls intrinsic immunostimulatory activity

**DOI:** 10.64898/2026.12.03.771247

**Authors:** Chung Yi Tseng, Konlin Shen, Ryan C. Lee, Mohammadamir G. Moghadam, Kousha Kamal, Shawn M. Douglas, Leo Y.T. Chou

## Abstract

DNA origami nanostructures are widely used as programmable scaffolds for displaying biomolecules. While DNA is known to trigger innate immune sensors, how origami design controls that response remains poorly understood. This gap poses a safety concern and impedes the rational design of DNA materials built to direct immune responses. Here we show that the immunogenicity of DNA origami is tunable by design. In murine bone marrow-derived myeloid cells, DNA origami nanostructures trigger shape-dependent pro-inflammatory signaling through TLR9 at experimentally relevant doses. Surface chemistry redirects this response: oligolysine coatings suppress TLR9 activation, nearly abolishing it at high N:P ratios independently of cellular uptake. UV exposure also dampens immunogenicity, but only in structures whose staples are designed to crosslink. Endosome-disrupting formulations further reprogram the immune response by rerouting TLR9 recognition to cGAS-STING stimulation, resulting in type I interferon signaling. We identify the integrin CD11b as a predictor of both cellular uptake and downstream immune responses. Finally, we show that the scaffold strand is the primary driver of DNA origami immunogenicity, and that its sequence can be customized to tune innate immune activation. Together, these results establish structure, surface chemistry, and sequence as three design axes that govern DNA origami immunogenicity. This framework offers a new route to suppress unintended immune activation and engineer DNA nanostructures as programmable immunomodulators.

## INTRODUCTION

Immunogenicity is a fundamental determinant of biomaterial safety and efficacy. Materials designed for vaccines and immunotherapies must drive a strong but controlled immune response, whereas drug delivery platforms must evade immune detection to avoid rapid clearance and inflammation. DNA origami has emerged as a versatile platform for applications spanning vaccine adjuvants,^1–3^ antivirals,^4,5^ autoimmune therapies,^6,7^ and targeted drug delivery.^8,9^ Its design has advanced substantially through improved folding algorithms,^10–12^ biofunctionalization strategies,^13,14^ and stabilization chemistries.^15–18^ However, DNA origami’s intrinsic interactions with the immune system remain largely unoptimized in existing designs. Published work has largely focused on using DNA origami as a scaffold to spatially organize known immunostimulatory ligands, particularly in vaccine contexts.^1,3,4,6,19^ In contrast, the immunogenicity encoded by the nanostructure itself—through its sequence, shape, and surface chemistry—has not been treated as a design parameter. Moreover, the immune consequences of stabilization strategies routinely used for *in vivo* applications, such as oligolysine PEGylation^15,16^ and UV-welding,^17,20^ remain unknown. Addressing these gaps would enable deliberate design of DNA origami with either minimized or enhanced immunogenicity, tailored to the application.

The innate immune system senses foreign or mislocalized nucleic acids through pattern-recognition receptors (PRRs). Unmethylated CpG-rich single-stranded DNA activates Toll-like receptor 9 (TLR9), driving NF-κB-dependent production of inflammatory cytokines such as IL-6, whereas cytosolic double-stranded DNA activates the cGAS-STING pathway to trigger type I interferon (IFN) production. Nearly all DNA origami are assembled from the M13 phage genome, which contains numerous unmethylated CpG motifs. Yet how these sequences are sensed by TLR9 after being folded into double-stranded nanostructures remains unclear. Previous studies have reported highly variable immune responses. For example, Schüller et al. found that non-CpG-functionalized DNA origami tubes still activated dendritic cells, even under TLR9 knockout conditions, although confounding factors such as endotoxin or serum instability were not directly resolved.^2^ Other studies emphasized CpG-functionalized designs or used reporter cell lines with non-physiological uptake pathways, leaving effects in primary immune cells unexamined.^3,19^ Additional work has shown that DNA origami can induce activation markers and cytokine responses in both *in vitro* and *in vivo* settings, even in the absence of engineered CpG.^1,21^ In autoimmune settings, by contrast, DNA origami provoked minimal inflammatory responses.^6^ These variable outcomes suggest that DNA origami cannot be assumed to be immunologically inert, but instead elicits context-dependent innate immune responses. Differences in endotoxin contamination, nanostructure stability, cell type, and importantly—DNA origami design—are contributing factors, yet their specific roles have not been systematically examined.

Here, we systematically define how DNA origami design governs innate immune recognition in primary bone marrow-derived myeloid cells. We show that unmodified, M13-derived DNA origami of diverse shapes elicit robust TLR9-dependent inflammatory cytokine production under standard experimental conditions. We identify CD11b expression as a predictor of both cellular uptake and pro-inflammatory activation. We further demonstrate that surface chemistry, UV crosslinking, and scaffold sequence independently modulate immune activation. Together, these findings establish shape, surface chemistry, and sequence as three independent design axes governing DNA origami immunogenicity, providing a framework for the rational design of DNA nanomaterials as immune-evasive delivery systems and programmable immunomodulatory materials.

## RESULTS

### DNA origami elicits shape– and scaffold-dependent pro-inflammatory responses at biologically relevant concentrations

Prior studies on DNA origami immunogenicity varied in the structures examined and assay conditions used, making direct comparisons across the literature challenging. We therefore first established a standardized cell stimulation assay using ODN1826—a characterized murine TLR9 agonist of the same class as the licensed adjuvant HEPLISAV-B—as an internal benchmark. We chose primary bone marrow-derived myeloid cells (BMMs) from C57BL/6 mice because they are professional phagocytes that efficiently internalize nanomaterials, express a broad repertoire of nucleic acid PRRs, and are directly relevant to vaccine and immunotherapy applications.^1,22^ As an initial test structure, we focused on a barrel-shaped DNA origami (30 nm diameter × 60 nm height) previously employed in several biological studies (SFig. 1).^16,23–26^ Experiments were conducted in serum-free medium supplemented with 6 mM MgCl₂ (SFM+) to minimize confounding effects from nuclease degradation (SFig. 2). BMMs were stimulated with either barrels or ODN1826 at concentrations ranging from 0.1–40 nM for 6 hours, and cytokine secretion was assayed via ELISA as a functional readout of PRR activation (Fig. 1a). Specifically, we measured interleukin-6 (IL-6) as a marker for pro-inflammatory signaling, and interferon-beta (IFN-β) for type I interferon responses.

**Figure 1:**
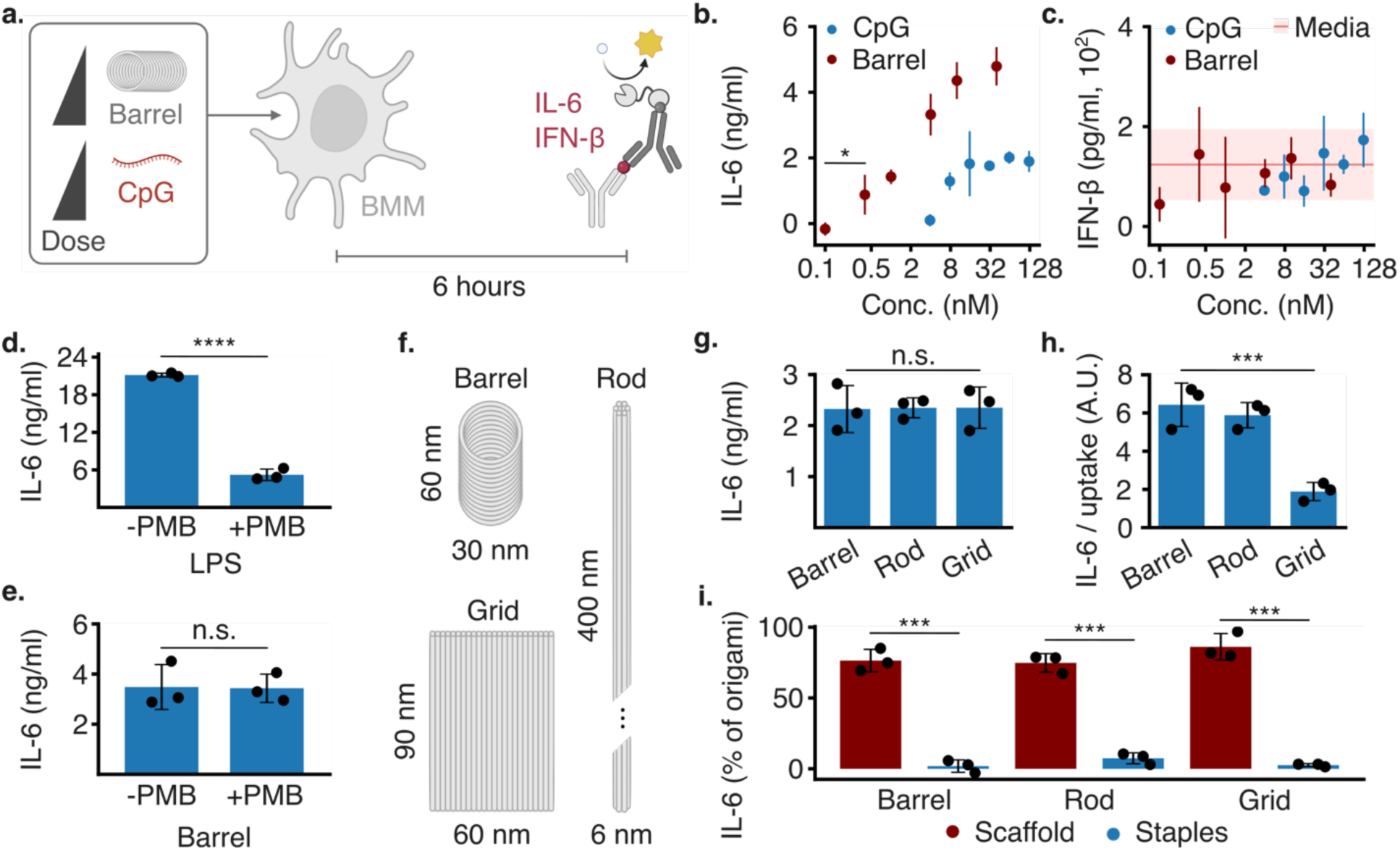
DNA origami elicits shape– and scaffold-dependent pro-inflammatory responses at concentrations typically used in the field. **a**, Schematic of the stimulation assay: bone marrow-derived myeloid cells (BMMs) were incubated with DNA origami barrels or the TLR9 agonist ODN1826, and secreted IL-6 or IFN-β were quantified by ELISA. **b,** IL-6 secretion by BMMs exposed to DNA origami barrels or ODN1826 across 0.1–40 nM for 6 hours; barrels induced IL-6 even at 0.5 nM, reaching levels comparable to a high dose of ODN1826. Student’s *t*-test was used for statistical analysis. **c,** IFN-β secretion under the same conditions; barrels elicited negligible IFN-β across all doses. **d,e,** IL-6 response to an LPS control (**d**) and to barrels (**e**) with and without polymyxin B (PMB), confirming that the barrel response is not driven by endotoxin. Student’s *t*-test was used for statistical analysis. **f,** Dimensions of the three DNA origami shapes compared: barrels (30 × 60 nm), rods (6 × 400 nm) and grids (60 × 90 × 2 nm). **g,** IL-6 secretion by BMMs incubated with 1 nM barrels, rods or grids for 6 hours in serum-free RPMI-1640 (ATCC modification) supplemented with 6 mM MgCl₂ (SFM+). One-way ANOVA with Tukey’s HSD test was used for statistical analysis. **h,** IL-6 from **g** normalized to cellular uptake (area under the uptake-time curve); barrels and rods elicited >3-fold more IL-6 per unit uptake than grids. One-way ANOVA with Tukey’s HSD test was used for statistical analysis. **i,** IL-6 secretion in response to barrels, rods and grids versus their scaffold and staple strands; the scaffold accounted for 75– 85% of the response whereas the staples elicited negligible IL-6. Student’s *t*-test was used for statistical analysis. Data are mean ± standard deviation of n = 3 biological replicates. Significance thresholds: * *p* < 0.05, *** *p* < 0.001, **** *p* < 0.0001, n.s. = not significant.

**Figure 2:**
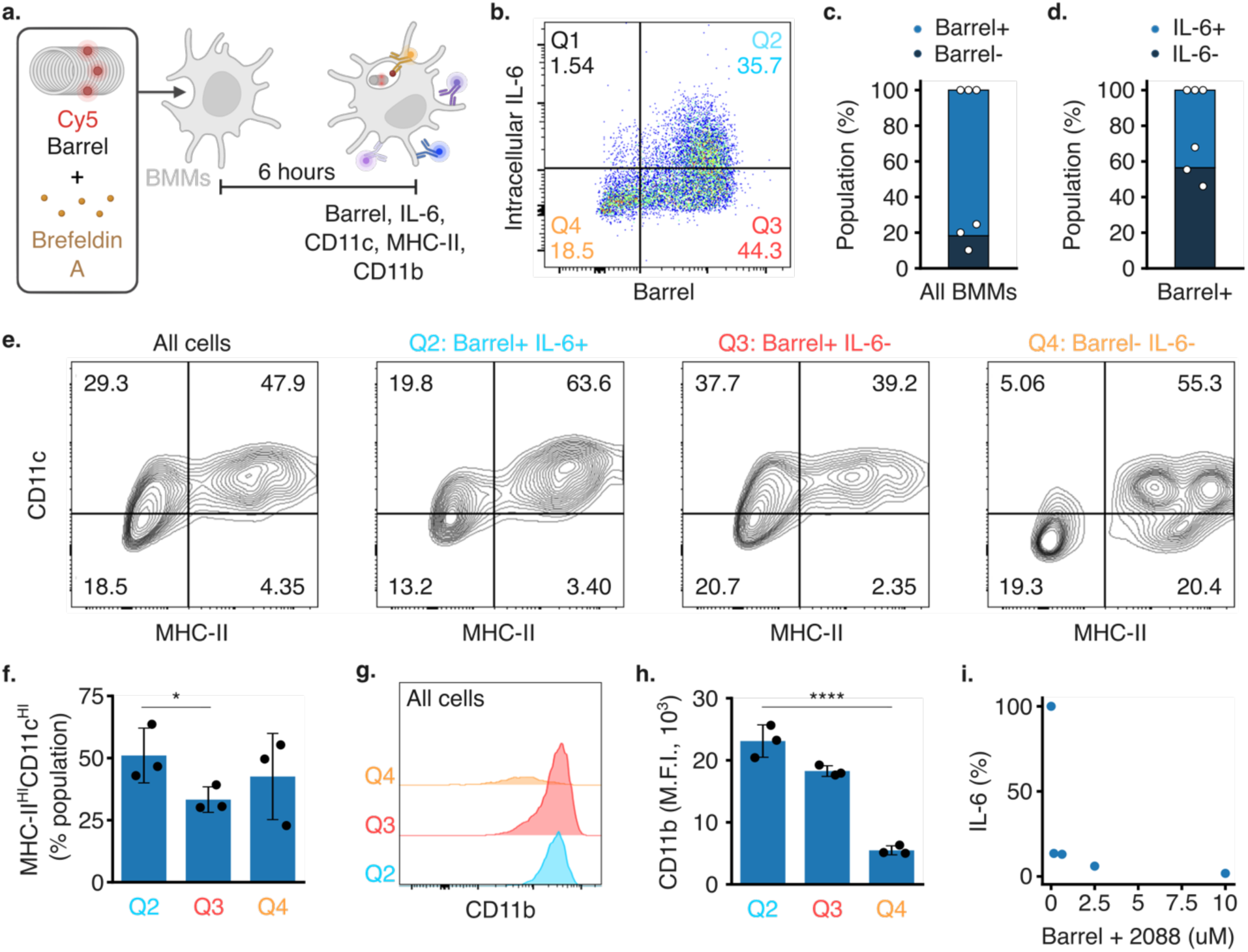
DNA origami uptake strongly correlates with CD11b expression and pro-inflammatory response to DNA origami is driven by TLR9. **a,** Schematic of the stimulation assay: BMMs were incubated with DNA origami barrels labeled with Cy5 in the presence of the secretion inhibitor Brefeldin A for 6 hours. Barrel uptake, IL-6 response, and expression of CD11c, MHC-II, and CD11b were measured by flow cytometry. **b,** Gating strategy that resolves BMMs by barrel internalization and intracellular IL-6. **c,** Proportion of BMMs that internalized barrels (∼80%). **d,** Proportion of barrel^+^ BMMs that produced IL-6 (∼50%). **e,f,** Representative MHC-II versus CD11c plots for each quadrant in **b** (**e**) and quantification showing that barrel^+^IL-6^+^ BMMs are enriched for the CD11c^HI^MHC-II^HI^ (dendritic cell-like) subset relative to barrel^+^IL-6^-^ BMMs (**f**). Student’s *t*-test was used for statistical analysis. **g,h,** Representative histograms (**g**) and quantified mean fluorescence intensity (**h**) showing that CD11b expression correlates with barrel uptake in BMMs. One-way ANOVA with Tukey’s HSD test was used for statistical analysis. **i,** IL-6 secretion by barrel-stimulated BMMs across increasing concentrations of the TLR9 antagonist ODN2088, showing dose-dependent suppression with near-complete abrogation at 10 μM. Data are mean ± standard deviation of n = 3 biological replicates. Significance thresholds: * *p* < 0.05, **** *p* < 0.0001.

Barrels induced IL-6 production at concentrations as low as 0.5 nM, and at levels comparable to that elicited by ODN1826 at 40 nM (Fig. 1b). This is notable because *in vitro* studies routinely use DNA origami above 0.5 nM^3,6^ while *in vivo* studies have administered concentrations as high as 600 nM,^21^ indicating pro-inflammatory responses can occur at concentrations used in most applications to date. On a per-mass basis, barrels were approximately two orders of magnitude less potent than ODN1826 (SFig. 3). In contrast to IL-6 signaling, barrels elicited negligible levels of IFN-β even at high doses (Fig. 1c). To exclude endotoxin contamination as a confounding factor in these measurements, we verified that all barrel preparations contained <0.1 EU mL^-1^ of endotoxins (SFig. 4), and that the IL-6 response was unchanged in the presence of polymyxin B (PMB), a lipopolysaccharide (LPS) inhibitor (Fig. 1d, e). Together, these results indicate that DNA origami barrels drive a *bona fide* pro-inflammatory response, characterized by IL-6 but not IFN-β production, at concentrations relevant to biological applications.

**Figure 3:**
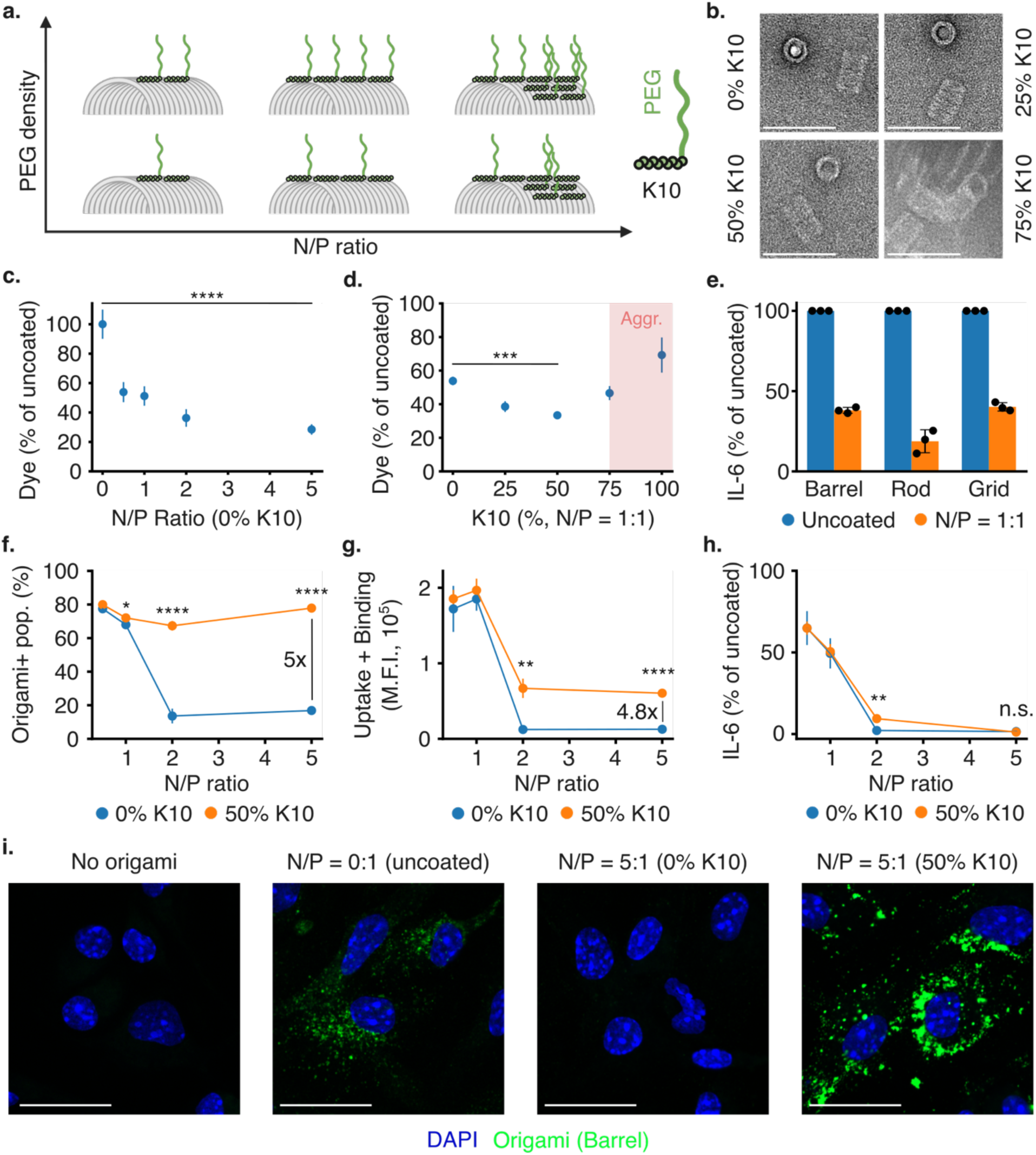
Surface coatings decouple cellular uptake from the immune response to DNA origami. **a**, Schematic of the coating strategy: total coating density is set by the nitrogen-to-phosphate (N:P) ratio, while PEG density at fixed N:P is tuned by blending PEGylated oligolysine (K10-PEG) with unconjugated K10. **b,** Representative TEM micrographs of barrels across different K10 blends at N:P = 5:1. K10 blends ≥ 75% resulted in aggregation. Scale bars are 100 nm. **c,d,** Coating extent on barrels as a function of N:P ratio (**c**) and K10 blend (**d**), measured by an intercalating dye displacement assay. One-way ANOVA with Tukey’s HSD test was used for statistical analysis. **e,** IL-6 secretion by BMMs incubated with coated barrels, rods and grids, showing shape-dependent suppression (∼50% for barrels and grids, ∼80% for rods) compared to their uncoated equivalent. **f,** Fraction of barrel^+^ BMMs as a function of N:P ratio; a 50% K10 blend restored the percentage of barrel^+^ BMMs ∼5-fold at N:P ≥ 2:1. Student’s *t*-test was used for statistical analysis. **g,** Uptake as a function of N:P ratio; a 50% K10 blend restored uptake ∼5-fold at N:P ≥ 2:1. Student’s *t*-test was used for statistical analysis. **h,** IL-6 secretion as a function of N:P ratio, where K10-blended coatings matched the response of barrels coated with 100% K10-PEG. Student’s *t*-test was used for statistical analysis. **i,** Representative confocal images confirming internalization of blended-coating barrels. Scale bars are 20 μm. Data are mean ± standard deviation of n = 3 biological replicates. Significance thresholds: * *p* < 0.05, ** *p* < 0.01, *** *p* < 0.001, **** *p* < 0.0001, n.s. = not significant.

**Figure 4:**
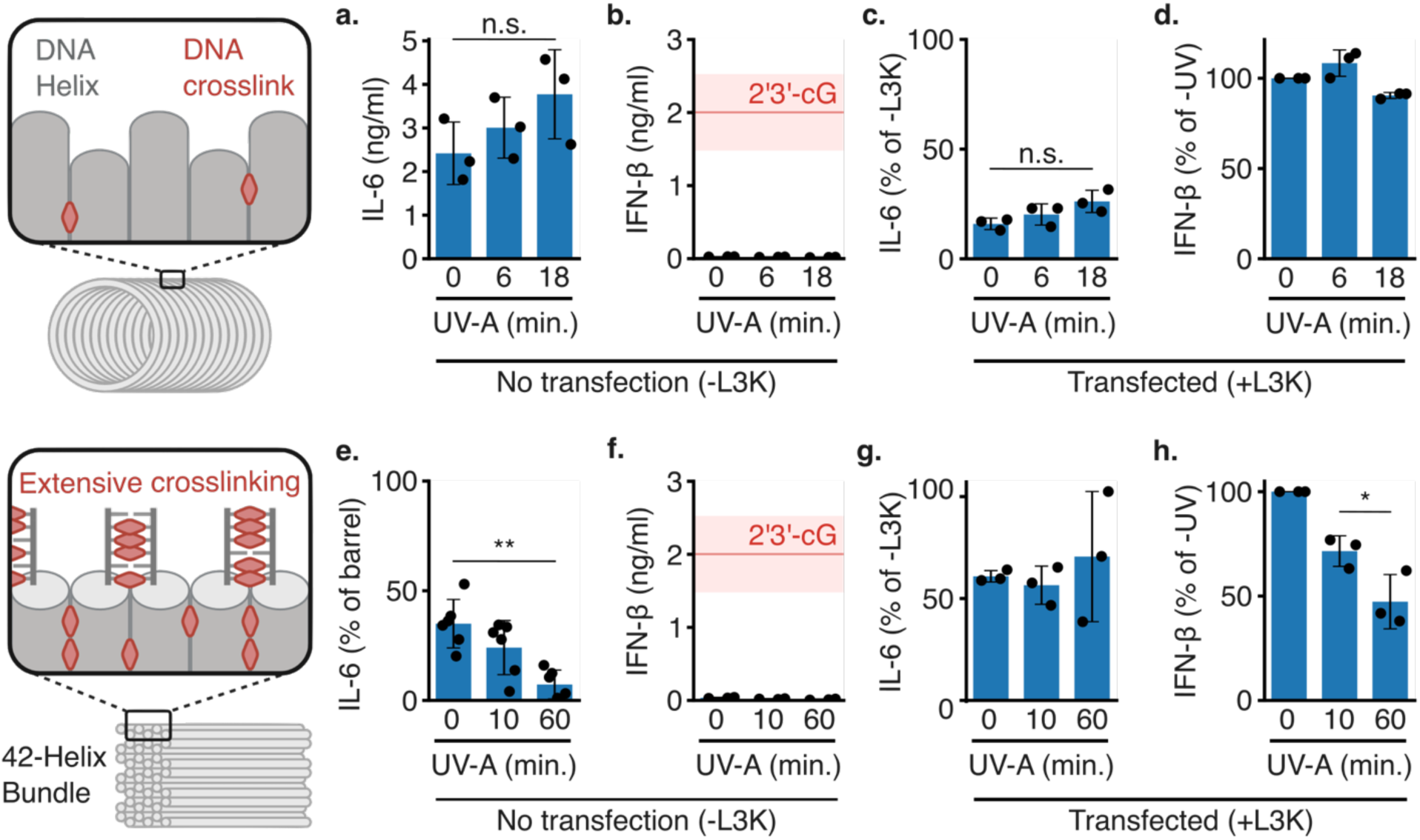
UV-welding stabilizes DNA origami and can be designed to dampen immunogenicity. **a**, IL-6 secretion by BMMs exposed to barrels irradiated with UV-A for up to 18 min; exposure had no significant effect. **b,** IFN-β secretion under the same conditions; UV-A-irradiated barrels did not induce IFN-β. **c,** IL-6 secretion in response to barrels transfected with Lipofectamine 3000 (L3K) at the indicated UV-A exposures. Transfection strongly suppressed IL-6. **d,** IFN-β secretion by transfected barrels across UV-A exposures; transfection induced IFN-β, which UV-A did not meaningfully change. **e,** IL-6 secretion by BMMs exposed to non-transfected 42-helix bundles (42HB) irradiated with UV-A for up to 60 min. Unlike barrels, staple sequences for the 42HB were designed to maximize UV-welding. 42HB elicited only ∼36% of the IL-6 produced by barrels, which decreased significantly with UV-A. **f,** IFN-β secretion by non-transfected 42HB; IFN-β was not elicited at any UV-A exposure. **g,** IL-6 secretion by transfected 42HB across UV-A exposures. IL-6 was consistently suppressed by ∼50% in transfected 42HB compared to non-transfected 42HB. **h,** IFN-β secretion by transfected 42HB across UV-A exposures; transfection induced IFN-β, which was dampened by ∼50% with UV-A exposure. Data are mean ± standard deviation of n = 3–6 biological replicates. One-way ANOVA followed by Tukey’s HSD test was used for all statistical analyses. Significance thresholds: * *p* < 0.05, ** *p* < 0.01, n.s. = not significant.

To determine whether this response is shape-dependent, we compared IL-6 induction across two additional DNA origami designs: “grids” (60 nm × 90 nm × 2 nm, M13mp18 scaffold) and “rods” (6 nm × 400 nm, p7308 scaffold) (Fig. 1f, SFig. 1). We found that all three structures induced similar levels of IL-6 (Fig. 1g). Consistent with the barrel, both rods and grids failed to elicit IFN-β (SFig. 5). Since cellular uptake of DNA origami is known to be shape-dependent, we quantified internalization of fluorescently labeled structures by flow cytometry, and normalized IL-6 response to uptake (SFig. 6). Signals of internalized structures were isolated by quenching cell surface-bound DNA origami signal using Trypan Blue and potassium iodide (SFig. 7).^27^ Following uptake normalization, barrels and rods elicited >3-fold higher IL-6 response than grids (Fig. 1h), suggesting that shape influences immunogenicity at least partly through differential uptake efficiency.

**Figure 5:**
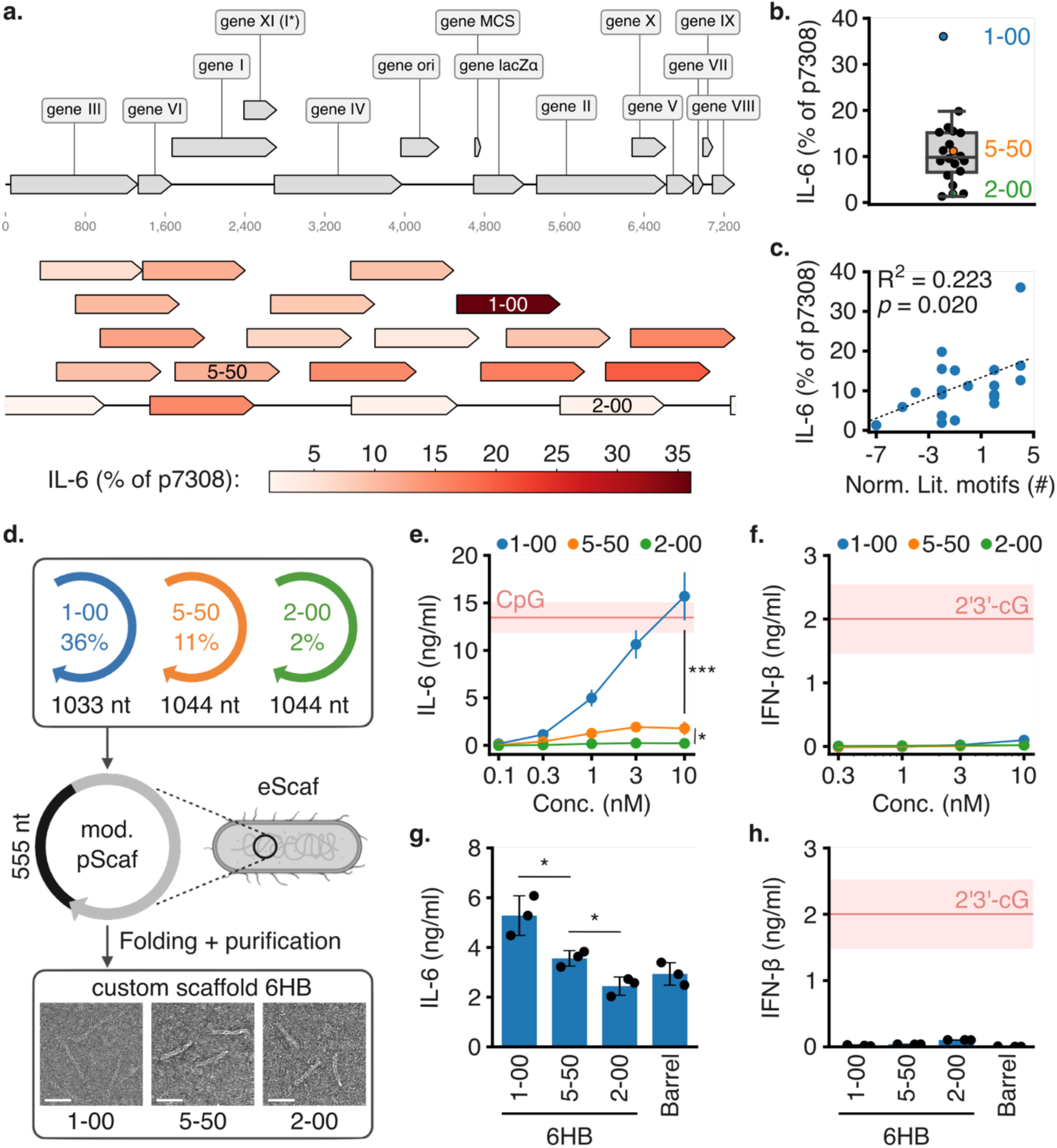
DNA origami immunogenicity is tunable by scaffold sequence. **a**, (Top) Gene map of the M13mp18 bacteriophage-derived p7308 scaffold. (Bottom) The immunogenicity and location of the twenty ∼1,000 nt subsequences isolated from the scaffold. **b,** Boxplot of scaffold segment immunogenicity with outliers highlighted in red. **c,** Correlation between the immunomodulatory motifs in each subsequence and their respective immunogenicity. Norm. Lit. motifs is based on previously reported immunomodulatory motifs and is calculated for each subsequence as the difference between the number of stimulatory and immune-inhibitory motifs. Linear regression was used to determine significance and R^2^. **d,** Synthesis of p7308-derived scaffolds with custom immunogenicity and their respective 6-helix bundles. Scale bars are 50 nm. **e,f,** IL-6 (**e**) and IFN-β (**f**) dose responses to single-stranded and circularized custom scaffolds. An independent-samples *t*-test with Holm-Bonferroni correction (α = 0.05) was used for statistical analysis. **g,h,** IL-6 (**g**) and IFN-β (**h**) responses to 1 nM of 6-helix bundles folded from custom scaffolds compared against barrels of equivalent mass. An independent-samples *t*-test with Holm-Bonferroni correction (α = 0.05) was used for statistical analysis. Data are mean ± standard deviation of n = 3 biological replicates. Significance thresholds: * *p* < 0.05, *** *p* < 0.001.

DNA origami nanostructures are composed of a long single-stranded “scaffold” DNA strand, typically the ∼7.2-kb M13 phage-derived DNA, and hundreds of shorter oligonucleotide “staple” strands. To dissect the contribution of individual components to immune activation, we separately incubated BMMs with barrels, grids, rods, and the respective scaffold and staple strands of each structure. The scaffold alone elicited 75–85% of the IL-6 elicited by intact DNA origami, while mass-equivalent amounts of the staples elicited negligible IL-6 (Fig. 1i). These results identify the scaffold strand as the primary contributor of DNA origami immunogenicity, and a prime design target for engineering DNA origami immune responses.

### CD11b^HI^ cells mount TLR9-dependent pro-inflammatory response to DNA origami

Prior to stimulation, BMMs were differentiated using the standard granulocyte-macrophage colony-stimulating factor (GM-CSF) protocol, known to yield a mixed population of both dendritic cells and macrophages. Dendritic cells are characterized by higher co-expression of the surface markers MHC-II and CD11c, whereas macrophages express lower levels of both markers.^28,29^ To determine whether a specific BMM subset was responsible for DNA origami uptake and IL-6 production, we quantified barrel internalization using Cy5 labeling and intracellular IL-6 production following Brefeldin A treatment, then resolved the populations by flow cytometry (Fig. 2a, b). Approximately 80% of BMMs internalized barrels (Fig. 2c), yet only ∼50% of these barrel-positive cells produced IL-6 (Fig. 2d). Among cells that both took up barrels and produced IL-6 (barrel⁺IL-6⁺), a significantly larger fraction was CD11c^HI^MHC-II^HI^, compared to barrel^+^IL-6^-^ cells (Fig. 2e, f). This indicates that dendritic cell-like BMMs are disproportionately represented among DNA origami-responsive cells, indicating that cellular heterogeneity contributes to the incomplete IL-6 response to barrels.

We next examined DNA origami uptake as a function of CD11b expression. CD11b is an integrin involved in myeloid cell adhesion, migration, and particle uptake.^30–33^ In dendritic cells, high CD11b expression has been used to define Type 2 conventional dendritic cells (cDC2), which specialize in MHC-II presentation to CD4+ T cells.^34^ Across the BMM population, CD11b expression strongly correlated with barrel uptake (Fig. 2g, h), and this association was maintained within the CD11c^HI^MHC-II^HI^ dendritic cell-like subset (SFig. 8). We next asked whether CD11b drives DNA origami uptake in BMMs. siRNA-mediated knockdown (KD) of CD11b did not reduce barrel internalization, which remained comparable to that of CD11b^HI^ control BMMs (SFig. 9). Thus, CD11b expression marks BMMs with high DNA origami uptake but is not itself required for internalization.

We next sought to identify the specific PRRs responsible for DNA origami sensing. Since TLR9 regulates endosomal DNA sensing and DNA origami uptake has been shown to be confined to the endosomal pathway,^35^ we hypothesized that TLR9 drives the IL-6 response to DNA origami. To test this, we measured IL-6 secretion from BMMs exposed to barrels in the presence of ODN2088, a TLR9-selective antagonist. ODN2088 suppressed IL-6 in a dose-dependent manner, with near-complete abrogation at 10 μM (Fig. 2i, SFig. 10). ODN2088 did not affect BMM viability, barrel uptake, or baseline IL-6 across the doses tested (SFig. 11). These results implicate TLR9 as the primary sensor of uncoated DNA origami in BMMs.

### Surface coatings modulate cellular uptake and immune response to DNA origami

DNA origami developed for biological applications are commonly surface-modified with polymers to resist nuclease digestion or low salt-denaturation. In particular, coatings based on an oligolysine (K10)-*block*-poly(ethylene glycol) co-polymer (K10-PEG) have been used in several cellular and *in vivo* studies.^1,24,36^ However, the immunogenic contributions of K10-PEG coatings remain uncharacterized.

To study coating effects on DNA origami immunogenicity, we first developed a method to independently adjust K10 and PEG density on DNA origami structures (Fig. 3a). Briefly, we controlled total coating density by adjusting the nitrogen-to-phosphate (N:P) ratio, while PEG density at any given N:P ratio is tuned by blending K10-PEG with unconjugated K10. We used this method to coat the barrel across a range of N:P ratios from 0:1 (uncoated) to 5:1 (SFig. 12). Increasing surface coverage was confirmed using a previously established nucleic acid intercalator dye displacement assay,^16^ while colloidal stability was assessed by TEM (Fig. 3b, c). These tests revealed that DNA origami barrels tolerated up to 50% K10 substitution before aggregating (Fig. 3b, d, SFig. 12–14).

We next assessed whether K10-PEG affected IL-6 signaling by DNA origami. We first exposed BMMs to Alexa Fluor® 488-labeled barrels, grids, and rods coated with 100% K10-PEG at N:P of 1:1, and measured IL-6 production. K10-PEG reduced IL-6 response elicited by all three structures in a shape-dependent manner, with 50% suppression for barrels and grids, and almost 80% suppression for rods (Fig. 3e). We hypothesized that suppression was mediated by reduced uptake. To test this, we tracked the internalization of all three shapes by eliminating fluorescence signals from surface-bound DNA origami with a solution of Trypan Blue and potassium iodide, a membrane-impermeable green fluorescence quencher. Surprisingly, K10-PEG at this ratio had minimal effect on DNA origami internalization, despite PEG’s known role in lowering nanoparticle-cell interactions (SFig. 15). We discovered this discrepancy was due to differences in the surface binding of DNA origami to BMMs, where K10-PEG dampened surface binding but not internalization (SFig. 16). Uptake-adjusted IL-6 production showed a diminished yet significant difference in IL-6 response across structures (SFig. 17). Our results suggest that coating with K10-PEG significantly lowers immune sensing of DNA origami in a shape-dependent manner, and that differences in internalization has only modest effects on this observation.

We next assessed the effects of coating N:P ratio and PEG density on BMM uptake and IL-6 signaling. Increasing N:P ratio substantially lowered BMM uptake of barrels, both in terms of the percentage of barrel^+^ cells (Fig. 3f) and magnitude of uptake (Fig. 3g, SFig. 18), and correlated with reduced IL-6 signaling (Fig. 3h). We next tested how reducing PEG density affects cellular uptake. We coated DNA origami with defined molar mixtures of K10-PEG and K10, while maintaining a fixed N:P ratio. Relative to DNA origami coated with 100% K10-PEG, replacing half of K10-PEG with K10 increased both the percentage of barrel^+^ cells (Fig. 3f) and their uptake efficiency (Fig. 3g, SFig. 18) by ∼5-fold at N:P ≥ 2:1. Confocal imaging of these cells confirmed barrel internalization (Fig. 3i). Notably, IL-6 production for the 50% K10-blended coatings was comparable to that of barrels coated with 100% K10-PEG across all N:P ratios tested (Fig. 3h). These results demonstrate that PEG and K10 serve important yet distinct roles in the cellular uptake and immune recognition of DNA origami: increasing PEG density suppresses uptake, whereas K10 coating dampens the immune response independently of uptake. Crucially, independent control over these parameters enabled uptake to be decoupled from inflammatory response. More broadly, these results suggest a new functional role for the surface coating in mediating DNA origami immunogenicity.

### Effective UV-welding dampens DNA origami immunogenicity

UV-welding is another established strategy to enhance the structural stability of DNA origami by inducing covalent crosslinks within the nanostructure.^17,20^ However, whether this modification alters innate immune recognition of DNA origami remains unknown, despite the well-established ability of UV-induced DNA damage to modulate inflammatory signaling in other contexts.^37–39^ We therefore asked whether the UV exposure itself, or specific crosslinks induced by UV-welding, affect DNA origami immunogenicity. To address this, we first characterized the structural and immunological effects of UV-welding on the barrel used throughout this study, and then tested whether our conclusions generalized to a UV-welding-optimized 42-helix bundle (42HB).^17^

We first established UV-welding conditions for the barrel by systematically varying UV-A and UV-C exposure. Increasing UV-A exposure from 0 to 30 minutes progressively increased UV-induced modification without destroying the overall nanostructure, evidenced by mobility shift of a defined band in agarose gel electrophoresis (SFig. 19). In contrast, increasing UV-C exposure led to increased band smearing, suggestive of loss of DNA integrity. Consistent with successful UV-welding, UV-A-treated barrels exhibited increased thermal stability and remained structurally intact in cell culture medium (SFig. 20, 21). Because UV-C destroyed the nanostructure, subsequent studies focused on non-destructive UV-A treatment.

Despite the increased stability of the barrel, UV-A treatment had little effect on its inflammatory signaling. IL-6 production remained largely unchanged across UV-A exposure times, showing only a modest, non-significant increase (Fig. 4a, SFig. 22), while IFN-β remained undetectable (Fig. 4b). Together, these findings indicate that UV exposure alone has minimal impact on DNA origami immunogenicity.

This observation contrasts with previous reports that UV-irradiated genomic DNA enhances IL-6 and type I interferon production.^37^ For example, UV-irradiated genomic DNA resists digestion by the cytosolic nuclease TREX1 and augments interferon production by engaging the cGAS-STING pathway. We hypothesized that this discrepancy reflects differences in subcellular localization rather than UV modification itself. To test this, non-treated and UV-treated barrels were delivered directly into the cytosol of BMMs using Lipofectamine 3000. Under these conditions, IL-6 production decreased by more than 70% relative to non-transfected barrels (Fig. 4c), suggestive of reduced endosomal TLR9 signaling. In contrast, IFN-β signaling increased markedly with transfection (SFig. 23) and remained largely unchanged across UV exposure times (Fig. 4d). Pharmacological inhibition of cGAS with TDI-6570 nearly completely abolished IFN-β production (SFig. 24), demonstrating that the cGAS-STING pathway mediates the cytosolic immune sensing of DNA origami. These responses were not seen in lipofectamine-only controls, occurred independently of TLR9, and were not attributable to differences in cellular uptake or viability (SFig. 25). Together, these results indicate that controlling the subcellular localization of DNA origami controls its innate immune responses, while UV exposure had minimal impact.

We next asked whether altering UV-welding capacity via staple design alters this conclusion. Unlike the barrel, the 42HB had been optimized for UV-welding by incorporating thymidine-rich extensions at staple crossovers and termini to promote the formation of cyclobutane pyrimidine dimers (CPDs).^17^ We confirmed successful assembly (SFig. 26) and progressive UV modification (SFig. 27) using agarose gel electrophoresis.^17^ Notably, non-UV-treated 42HB elicited only ∼36% of the IL-6 response induced by the barrel, potentially reflecting differences in the baseline accessibility of DNA motifs due to the dense poly-T “brush” extensions.^40^ Unlike the barrel, however, increasing UV exposure progressively reduced IL-6 production elicited by the 42HBs (Fig. 4e), suggesting that engineered CPD crosslinks can further attenuate inflammatory signaling.

Consistent with the barrel, 42HBs failed to induce detectable IFN-β without transfection (Fig. 4f). Transfection reduced IL-6 by ∼50% relative to non-transfected 42HBs (Fig. 4g), while increasing IFN-β production, similar to the barrel. However, unlike the barrel, IFN-β signaling induced by 42HBs progressively decreased with increasing UV exposure (Fig. 4h). Together, these findings indicate that engineered CPD crosslinks can attenuate DNA origami-mediated activation of both endosomal and cytosolic DNA sensing pathways. Whereas UV exposure alone has little influence on innate immune recognition, effective UV-welding enabled by rational staple design suppresses inflammatory signaling while preserving nanostructure stability. More broadly, these findings identify structural crosslinking as a strategy for reducing DNA origami immunogenicity and suggest that chemical modifications which alter DNA accessibility and conformational dynamics can change how innate immune sensors perceive DNA nanostructures.

### Scaffold sequence enables programmable control of DNA origami immunogenicity

Given our observation that the scaffold strand is the primary driver of TLR9 signaling elicited by DNA origami (Fig. 1, 2), we next asked whether its sequence could be designed to modulate this response. To determine how immunogenicity is distributed across the scaffold, we generated twenty overlapping ∼1,000-nt single-stranded segments spanning the p7308 scaffold using polymerase chain reaction followed by exonuclease digestion and gel extraction. We exposed each ssDNA fragment to BMMs in the presence of PMB, and measured IL-6 secretion. Individual segments elicited, on average, ∼10% of the IL-6 induced by the full-length p7308, close to the 13.8% expected based on their relative lengths (Fig. 5a). However, the inflammatory activity varied substantially between fragments, with the most potent eliciting >3-fold higher IL-6 than the mean, while some fragments elicited negligible responses (Fig. 5b, SFig. 28). These results indicate that immunostimulatory potential is unevenly distributed along the scaffold sequence, suggesting that local sequence composition influences TLR9 activation.

To identify sequence features underlying this variability, we first examined whether immunogenicity could be explained by CpG abundance, the canonical determinant of TLR9 activation. Surprisingly, IL-6 production did not correlate with the number of CpG motifs in each fragment (SFig. 29), indicating that CpG content alone is insufficient to explain the observed differences. Previous studies have reported both immune-stimulatory and immune-inhibitory DNA motifs.^41–44^ We next considered whether the balance between such DNA motifs better predicted activity. Using a curated set of immune-stimulatory and –inhibitory DNA motifs (STable 1), we assigned each fragment a normalized motif score by subtracting inhibitory motifs from stimulatory motifs. This metric showed a modest but significant correlation (R² = 0.223, *p* = 0.020; Fig. 5c), suggesting that both motif classes contribute to immunogenicity, alongside additional, yet-unidentified features, such as other motifs and secondary structures. As a parallel unbiased approach, we analyzed all 5- to 7-mers within p7308 using randomized Lasso with stability selection to nominate candidate motifs. Although this analysis returned 20 motifs that correlated strongly with IL-6 (SFig. 30), all but one—a previously reported stimulatory motif—failed experimental validation (data not shown). Together, these results suggest that scaffold immunogenicity arises from complex sequence features not explained by known TLR9 motifs alone, and that larger sequence-function datasets will be required to build predictive models.

Rather than attempting to fully predict immunogenicity from sequence, we next asked whether scaffold subsequences with previously characterized immune activity could instead be used to engineer DNA origami with tunable inflammatory responses. Using the eScaf system,^45^ we generated three ∼1,600-nt custom scaffolds from the p7308 fragments we characterized as having either high (1-00), medium (5-50), or low (2-00) immunogenicity (Fig. 5b, d). DNAzyme recognition sites were incorporated on either side of the subsequence to allow optional excision of the subsequence, although the circularized scaffolds were used directly in all subsequent experiments. Following bacterial production and endotoxin purification, the custom scaffolds were incubated with BMMs at final concentrations up to10 nM. IL-6 production closely mirrored that of the corresponding linear fragments, despite circularization and the addition of a conserved 555-nt scaffold backbone necessary for production in eScaf (Fig. 5e). None of the scaffolds elicited IFN-β (Fig. 5f), consistent with what we observed for the full-length scaffold and DNA origami.

We next asked whether the immunogenicity of these custom scaffolds persisted after they were folded into DNA origami. Using caDNAno, we designed a 6-helix bundle (6HB) architecture (6 nm diameter × 75 nm length) for all three scaffolds, and confirmed their successful synthesis and purification (Fig. 5d, SFig. 31, 32). We then exposed BMMs to 1 nM of each 6HB, or to the barrel origami at an equivalent DNA mass (0.156 nM), and measured IL-6 production. Despite having nearly identical size and architecture, the three 6HBs elicited significantly different inflammatory responses that recapitulated the immunogenicity ranking of their parent scaffolds (Fig. 5g). Notably, 6HBs folded from the highly immunogenic 1-00 custom scaffold elicited ∼1.5-fold and ∼2-fold higher IL-6 as compared to 6HBs folded from the less immunogenic 5-50 and 2-00 custom scaffolds, respectively, and were also nearly twice as inflammatory as barrels of equivalent DNA mass. None of the 6HBs elicited IFN-β (Fig. 5h). Together, these findings demonstrate that scaffold sequence can be used as an independent design parameter to program DNA origami immunogenicity, even when nanostructure architecture is held constant.

### Conclusions

In summary, we establish that the immunogenicity of DNA origami is not an intrinsic liability but a tunable property governed by structure, surface chemistry, and sequence. Working in primary murine myeloid cells, we show that: 1) uncoated, M13-derived origami drives shape-dependent pro-inflammatory (IL-6) signaling through TLR9 at concentrations routinely used *in vitro* and *in vivo*; 2) CD11b marks both cellular uptake and the downstream response, with CD11c^HI^MHC-II^HI^ dendritic cells as the dominant responders, suggesting either promoting or preventing DNA origami uptake by this cell population as a strategy to control their immune response *in vivo*; 3) oligolysine-PEG coatings suppress TLR9 activation and decouple the immune response from uptake; 4) endosome-disrupting formulations reroute sensing from TLR9-driven IL-6 toward cGAS-STING-driven type I interferon; 5) UV-welding, paired with appropriate staple design, dampens immunogenicity while reinforcing DNA origami stability; and 6) scaffold is the primary immunogenic driver, and its sequence customization can tune the innate immune response of otherwise identical structures. Importantly, these axes leave the origami’s addressable handles untouched, and are therefore compatible with the cargo functionalization strategies central to most DNA origami applications.

As with any study, there are limitations. First, our findings derive from primary murine bone marrow-derived myeloid cells *in vitro*; given species differences in TLR9 sequence preference and the added complexity of the *in vivo* milieu, validation in human cells and *in vivo* models will be essential to better guide DNA origami design. Second, while oligolysine-PEG coatings suppress TLR9 beyond what reduced uptake alone can explain, the basis of this uptake-independent suppression remains unresolved.

One intriguing possibility is that structural stabilization limits endosomal degradation of DNA origami. TLR9 recognizes short CpG-containing oligonucleotides, whereas activation by genomic DNA and larger DNA assemblies (such as CpG-A) requires prior processing by endo-lysosomal DNase II to generate the stimulatory ligands.^46^ Consistent with this model, both oligolysine-PEG coating and UV-welding—strategies expected to increase resistance to nuclease degradation— attenuated inflammatory responses of DNA origami. Directly testing whether DNase II-mediated processing is required for TLR9 activation by DNA origami warrants future work.

Our findings also suggest that structural stabilization regulates the cytosolic sensing of DNA assemblies. Following transfection into the cytosol, increasing UV-induced CPD crosslinking on DNA origami progressively reduced type I interferon responses mediated by the cGAS-STING pathway. Unlike TLR9, cGAS recognizes intact double-stranded DNA through cooperative binding and oligomerization along the DNA duplex.^47^ Increased crosslinking density may therefore interfere with cGAS binding, oligomerization, or the conformational flexibility required for productive signaling. Determining how structural crosslinking influences cGAS activation will require direct biochemical and structural investigation.

Third, although scaffold sequence clearly influences immunogenicity, our motif analyses explained only a modest fraction of the variance and largely failed independent validation. This indicates that predictive, forward design of sequence immunogenicity will require substantially larger sequence-inflammation datasets together with more sophisticated computational approaches capable of capturing higher-order sequence features beyond individual motifs.

Together, our findings reframe immunogenicity as a programmable parameter rather than an uncontrolled side effect of DNA origami being developed for biological applications. We anticipate that combining these design axes—sequence, structure, and surface chemistry—will aid DNA nanostructure translation into clinically relevant nanomedicines, whether as programmed immunomodulators for vaccines or immunotherapies, or as immune-silent drug delivery systems.

## METHODS

All experiments were carried out in accordance with the Canadian Council on Animal Care guidelines for use of animals in research.

### Endotoxin purification

2% (v/v) Triton X-114 (Sigma Aldrich, 93422-250ML) was added to the DNA solution and mixed via inversion. The mixture was then placed on ice for 30 minutes, followed by a 5-minute hold at 37 °C, before being spun at 21,130 *g* for 30 minutes at 37 °C. The upper, aqueous phase containing the DNA was carefully transferred to a new, endotoxin-free tube without disturbing the bottom, oily phase containing the endotoxins. This process was repeated until the DNA tested negative for endotoxins via chromogenic LAL assay or cell stimulation with polymyxin B. Typically, 10 rounds of purification were performed.

### DNA origami folding

DNA origami barrels, rods, grids, and 42-helix bundles were folded according to previous protocols^17,24^ with a ThermoFisher ProFlex PCR. DNA origami barrels were folded using 10 nM of p7308 ssDNA scaffold (Guild Biosciences, D441-020-1mL) and 10-fold excess staples in barrel folding buffer (1X TE buffer containing 10 mM MgCl_2_). Annealing was performed over an 18-hour thermal ramp (65 °C for 15 minutes, 50–40 °C at 1 °C per 98 minutes and 11 seconds). DNA origami rods were folded using 10 nM of p7308 scaffold and 10-fold excess staples in rod folding buffer (1X TE buffer containing 8 mM MgCl_2_). Annealing was performed over an 18-hour thermal ramp (80 °C for 5 minutes, 65–25 °C at 1 °C per 26 minutes and 20 seconds). DNA origami grids were folded using 10 nM of M13mp18 ssDNA scaffold (Bayou Biolabs, P-107) and 20-fold excess staples in grid folding buffer (1X TE buffer containing 12.5 mM MgCl_2_). Annealing was performed over a 3-hour thermal ramp (80 °C for 5 minutes, 60–4 °C at 1 °C per 3.16 minutes). DNA origami 42-helix bundles were folded using 20 nM of p7560 scaffold (Guild Biosciences, D441-030-1mL100) with 10-fold excess staples in 42-helix bundle folding buffer (5 mM Tris, 1 mM EDTA, 5 mM NaCl, and 20 mM MgCl_2_). Annealing was performed over a 40-hour thermal ramp (65 °C for 15 minutes, 60–20 °C at 1 °C per 1 hour).

### DNA origami purification and functionalization

DNA origami barrels, rods, grids, and 42-helix bundles were purified via 2 rounds of polyethylene glycol (PEG) precipitation following previous protocols^48^ with minor modifications. Briefly, a 2X PEG precipitation buffer (2XPPB) was prepared according to the table below.

**Table 1.** Composition of 2XPPB.

| Reagent | Final concentration |
|---|---|
| PEG | 15% |
| TE | 1X |
| NaCl | 505 mM |
| MgCl<sub>2</sub> | 10 mM |
| MilliQ water | Top up reaction to intended volume |

Unpurified DNA origami were mixed with 2XPPB at a 1:1 volume ratio and were incubated at room temperature for 2 minutes. Samples were then spun at 16,000 *g* at 25 °C for 25 minutes. Supernatants were removed and pelleted DNA origami were resuspended in folding buffer for 30 minutes to an expected monomer concentration >30 nM.

For functionalization, DNA origami containing handles were incubated with Cy5- or Alexa Fluor® 488-conjugated anti-handles at 4-fold excess to the number of handles (6 handles) for >1 hour at 4 °C in the dark. Following functionalization, DNA origami were purified via 3 rounds of PEG precipitation, and the successful removal of staples was confirmed via agarose gel electrophoresis.

### Oligolysine-*b*-polyethylene glycol (K10-PEG) coating of DNA origami

To coat DNA origami, an equal volume of DNA origami at 20 nM was mixed with a 2X solution of coating molecules to achieve the desired ratio of nitrogens (in amines) to phosphates (in DNA).

The mixture of DNA origami and coating was incubated for at least 1 hour at 4 °C. The coated DNA origami could be kept at 4 °C for up to 24 hours prior to use. The following coating molecules were used:

**Table 2.** Molecules used to coat DNA origami.

|  |  |
|---|---|
| K10-PEG | Methoxy-poly(ethylene glycol)-block-poly(L-lysine hydrochloride) (Alamanda polymers, 050-KC010) |
| K10 | poly(L-lysine hydrochloride) (Alamanda polymers, 000-KC010) |

DNA origami were coated to varying extents by varying the N:P ratio from 0:1 to 5:1. For blended coatings, a percentage (25%, 50%, 75%, or 100%) of K10-PEG was replaced by K10 while maintaining the same N:P ratio. K10-PEG and K10 were mixed thoroughly by pipetting prior to being added to DNA origami.

### UV irradiation of DNA origami

To standardize the volume and mass of DNA being irradiated, DNA origami aliquots of 15 μL at 10 nM were prepared. Then, each aliquot was physically affixed against either the UV-A (365 nm) or UV-C (254 nm) face of a UV lamp (analytik jena, UVP UVGL-55). The UV lamp was then turned on for varying durations. To minimize the effect of heat for longer UV exposures, irradiation was broken down into 10-minute steps of continuous irradiation with 2-minute cooling periods between each step.

### Lipofectamine 3000 complexation with DNA origami

DNA origami were complexed with Lipofectamine 3000 according to manufacturer’s instructions. Briefly, 15 μL at 10 nM of DNA origami was combined with 8 μL of 1X folding buffer and 2 μL of P3000 reagent. Separately, 0.75 μL of Lipofectamine 3000 was combined with 24.25 μL of serum-free RPMI-1640 supplemented with 6 mM of MgCl_2_. Both mixtures were combined and allowed to incubate at room temperature for 15 minutes. Following incubation, each sample was topped up with 100 μL of MgCl_2_-supplemented serum-free RPMI-1640 and was used immediately for cell stimulation.

### Isolation of sub-sequences from the p7308

PCR was performed according to the table below to isolate each p7308 segment.

**Table 3.** Composition of PCR reaction for isolating each p7308 segment.

| Reagent | Final concentration |
|---|---|
| DNA template (p7308) | 20 pM |
| Taq reaction buffer | 1 X |
| Taq | 1 X |
| Deoxynucleotide mix | 0.5 mM |
| Forward primer | 0.5 µM |
| Reverse primer (5’-phos) | 0.5 µM |
| Nuclease-free water | Top up reaction to intended volume |

The following protocol was used for the PCR (50 μL):

**Table 4.** Thermocycling protocol used for the PCR reaction to isolate each p7308 segment.

| Initial denaturation | Cycling (30 cycles) | Final extension |
|---|---|---|
| 80 °C for 2 minutes and 2 seconds | 95 °C for 1 minute<br>45 °C for 30 seconds<br>68 °C for 7 minutes | 68 °C for 5 minutes |

Once the PCR was complete, the non-target strand was digested using Lambda exonuclease (New England Biolabs, M0262S), following manufacturer’s instructions. Target p7308 segments were gel purified using a 3% native polyacrylamide gel followed by elution into 1X TAE. Gel-purified samples were concentrated using the MinElute kit (QIAGEN, 28004). To scale up production for each segment, this process was repeated except the p7308 DNA template was replaced with their respective gel-purified amplicons for the PCR.

### eScaf production of custom scaffolds

Custom scaffolds were generated by cloning M13 fragments into the pScaf phagemid backbone^49^ and transforming the phagemids into the eScaf helper strain for cssDNA production.^45^ Briefly, M13 sequence targets were PCR amplified off either the p7308 DNA origami scaffold (Bayou Biolabs) or the M13mp18 helper plasmid (New England Biolabs) using primers containing BsmBI and BsaI extensions for Golden Gate cloning.^50^ Amplicons were gel purified and concentrated by ethanol precipitation, then resuspended in MilliQ water. Amplicons were first cloned into part plasmids using Golden Gate cloning with BsmBI digestion and T4 ligation. To create the target phagemids, part plasmids were cloned into pScaf also using Golden Gate cloning, but with BsaI digestion and T4 ligase. Phagemids were sequenced by whole plasmid sequencing (Plasmidsaurus) to confirm accuracy.

To generate custom scaffolds, eScaf was transformed with the appropriate phagemids. Transformants were grown in liquid culture at 30 °C with shaking overnight as preculture, then primary cultures were inoculated with 1/1000X volume of preculture. Primary cultures were grown at 30 °C for ∼16 hours before harvest.

To harvest DNA origami scaffold, eScaf cultures were chilled on ice for 35 minutes, then the bacteria and supernatant were separated by centrifugation (7,000 *g*, 4 °C, 15 minutes). The supernatant was decanted into a clean container. PEG8000 and NaCl were added to the supernatant to a final concentration of 40 g/L and 30 g/L, respectively, to precipitate the phage particles. The mixture was incubated on ice for 30 minutes, then centrifuged to pellet the phage particles (9,000 *g*, 4 °C, 15 minutes). The supernatant was removed, and the phage pellet was resuspended in TE buffer. The resuspended phage were spun at 15,000 *g*, 4 °C for 15 minutes to pellet residual bacteria and the resulting supernatant (containing the phage particles) was transferred to clean tubes. This procedure was repeated one more time, for a total of two “bacterial clean-up” spins. The phage coat was then stripped by sequential addition of 2X volumes of Qiagen P2 lysis buffer and 1.5X volumes of Qiagen P3 neutralization buffer. The mixture was incubated on ice for 15 minutes, then the precipitate was pelleted by centrifugation (15,000 *g*, 4 °C, 15 minutes). The resulting supernatants were transferred to clean tubes and 2X volumes of cold 100% ethanol were added to precipitate the cssDNA. The tubes were stored at –20 °C overnight then centrifuged (16,000 *g*, 4 °C, 15 minutes) to pellet the cssDNA. The cssDNA pellets were washed with 70% EtOH and spun again (15,000 *g*, 4 °C, 15 minutes). Finally, the supernatants were removed, and the tubes were left inverted on the benchtop to dry at room temperature for ∼30 minutes, before resuspension in MilliQ water. The concentration and A260/230 of the scaffold products were measured by UV spectroscopy using a NanoVue spectrophotometer (General Electric).

Scaffold product purity and sequence validation were confirmed by whole-plasmid sequencing (Plasmidsaurus) and by agarose gel electrophoresis using a 2% Tris-Borate-EDTA gel with both gel and running buffer containing 10 mM Mg^2+^.

### Custom scaffold-based 6-helix bundle design and synthesis

DNA origami 6-helix bundles using custom scaffolds were designed using caDNAno software. Structures were folded using 10 nM of custom scaffold and 10-fold excess staples in 6-helix bundle folding buffer (1X TE buffer containing 8 mM MgCl_2_). Folding was performed over an 18-hour thermal ramp (80 °C for 5 minutes, 65–25 °C at 1 °C per 26 minutes and 20 seconds). Folded structures were purified from excess staples using the same PEG purification protocol with an adjusted 2XPPB according to the table below.

**Table 5.** Composition of 2XPPB for purifying 6-helix bundles folded from custom scaffolds from their staples.

| Reagent | Final concentration |
|---|---|
| PEG | 20% |
| TE | 1X |
| NaCl | 505 mM |
| MgCl<sub>2</sub> | 10 mM |
| MilliQ water | Top up reaction to intended volume |

### Agarose gel electrophoresis

DNA origami were characterized using 2% (w/v) agarose gel electrophoresis. To cast the gel, 2.4 g of agarose (FroggaBio, A87) was dissolved in 120 mL of 0.5X TBE. The mixture was heated in the microwave, allowed to cool, and supplemented with 1.2 mL of 1 M MgCl_2_ and 5 μL of SYBR-Safe (Invitrogen, S33102) before being cast into the gel tray. Samples were run on ice at 65 V for 2 hours.

### Transmission Electron Microscopy

Samples at 1 nM were deposited on plasma-treated Formvar carbon grids (Ted Pella) and incubated for 2.5 minutes at room temperature. Excess sample was removed via wicking with filter paper. Grids were washed once with folding buffer. For staining, samples were incubated in 2% uranyl formate for 30 seconds. Excess stain was removed by blotting. Grids were air-dried for 5 minutes before imaging. A Talos L120C transmission electron microscope (120 kV, magnifications from 11,000X to 92,000X) was used to acquire micrographs.

### Fluorescence dye displacement assay to quantify extent of K10-PEG coating

Coated DNA origami samples were incubated with an intercalating nucleic acid dye (Promega, H1181) to achieve a final concentration of 1 nM DNA origami and 1X nucleic acid dye. The dye was allowed to intercalate for 1 hour at room temperature. Fluorescence measurements were acquired using a microplate reader (excitation: 495 nm, emission: 555 nm).

### ELISA

All dilutions were prepared using a 1% (w/v) BSA (Sigma Aldrich, A8022-100G) solution prepared in PBS (Gibco, 14190144) unless otherwise specified. All washing steps involved 3 rounds of washing with a PBS-Tween (Sigma Aldrich, 524653) wash buffer. 96-well high-binding flat-bottom half-area plates (Fisher Scientific, 07-200-37) were coated with capture antibody diluted in PBS overnight. The next day, the plate was washed and blocked with 2% (w/v) BSA for at least 1 hour. Blocked plates could be stored at 4 °C for up to 24 hours prior to use. Following blocking, plates were washed and supernatants and standards were added for 2 hours. Then, plates were washed and detection antibody was added for another 2 hours. After 2 hours, plates were washed and streptavidin-HRP was added for 20 minutes. Finally, plates were washed, substrate solution (Thermo Scientific, 34028) was added, and color development was stopped using 2 N sulfuric acid (BioShop, SUL500.1) diluted using MilliQ water after 20 minutes.

The following capture antibody, standard, detection antibody, and streptavidin-HRP were used for IL-6 and IFN-β ELISA:

**Table 6.** Reagents used for IL-6 and IFN-β ELISA.

|  |  |
|---|---|
| IL-6 | Capture antibody: BioLegend, 504502<br>IL-6 standard: BioLegend, 575709<br>Detection antibody: BioLegend, 504602<br>Streptavidin-HRP: BioLegend, 405210 |
| IFN-β | Mouse IFN-beta DuoSet ELISA (BioTechne, DY8234-05) |

### Alexa Fluor® 488 fluorescence quenching of cell surface-bound DNA origami

An Alexa Fluor® 488 fluorescence quenching solution was prepared by dissolving potassium iodide in Trypan Blue to a final concentration of 150 mM. The solution was then passed through a 0.22 μm filter. Fresh quenching solution was prepared for each experiment. Quenching experiments were performed exclusively for live cell flow cytometry. All handling was performed on ice. Following cell collection and processing after stimulation, cells were spun down at 500 *g* for 5 minutes at 4 °C in a 96-well V-bottom plate. Buffer was decanted and cells were resuspended to a final volume of 75 μL. At the flow cytometer, samples were transferred to flow tubes and mixed with 125 μL of quenching solution immediately prior to measurement on the flow cytometer. Cells remained in the quenching solution for no more than 5 minutes.

### Correlation analysis between sequence motifs and inflammation

For each p7308 sub-sequence, the number of CpG motifs or literature-derived motifs were quantified. For literature-derived motifs, a “Normalized Literature Motifs” variable was calculated by subtracting the number of immune-inhibitory motifs from the number of immune-stimulatory motifs for each sequence. For correlation, an Ordinary Least Squares regression was performed using statsmodel.api via Python.

### Flow cytometry

Flow cytometry was performed on the LSRFortessa X20. A minimum of 10,000 events per sample was collected. Data were analyzed using FlowJo. Fluorescent readings for experiments spanning multiple sessions were standardized with fluorescent calibration beads (Spherotech, URCP-38-2K) such that the median fluorescent intensity remained within 5% of the previous run.

### Poly-D-lysine coating of 8-well chamber slides

8-well chamber slides coated with poly-D-lysine were used for confocal microscopy experiments. To coat 8-well chamber slides (ThermoFisher, 154534), 200 μL of 0.1 mg mL^-1^ poly-D-lysine (Gibco, A3890401) was added per well for at least 12 hours. Excess poly-D-lysine was removed, and each well was washed 3 times with MilliQ water. 8-well chamber slides were used immediately.

### Confocal microscopy

Slides were imaged using a Nikon Eclipse Ti2 inverted confocal microscope equipped with a 100X oil objective.

### Bone marrow-derived myeloid cell isolation and differentiation

Bone marrow cells were harvested from 6–8-week-old C57BL/6 mice (Charles River) and differentiated immediately or cryopreserved. For differentiation, cells were cultured in RPMI 1640 (ATCC modification) containing 1% pen/strep, 10% FBS, and 20 ng mL^-1^ of GM-CSF (BioLegend, 576302) for 7 days. Half of the culture media was replaced every 2 days.

### Bone marrow-derived myeloid (BMM) cell stimulation

Differentiated BMM cells were dislodged by pipetting and seeded at 160,000 cells per well in a non-TC-treated 48-well plate (VWR, 10861-560) 24 hours before the experiment. For confocal microscopy, cells were seeded in poly-D-lysine-coated 8-well chamber slides. Immediately preceding the experiment, samples (e.g., DNA origami with or without a fluorophore tracker, scaffold or scaffold segments, staples, etc.) or controls were prepared by diluting them 10-fold in serum-free RPMI-1640 (ATCC modification) supplemented with 6 mM MgCl2 to a final concentration of 1 nM and a final volume of 150 μL unless otherwise specified. Where applicable, samples were supplemented with polymyxin B, Brefeldin A, ODN2088, or TDI-6570. Samples were also sometimes complexed with Lipofectamine 3000 according to manufacturer’s instructions. BMMs were stimulated by replacing culture media with the prepared samples or controls for 6 hours unless otherwise specified.

### Cell and supernatant collection

All handling was performed on ice. To collect supernatants for cytokine analysis following stimulation, supernatants were transferred to a 96-well V-bottom plate (Sarstedt, 82.1583.001) and cells were resuspended in 100 μL of PBS containing 0.5% BSA. Supernatants were spun down at 500 *g* for 5 minutes at 4 °C before aliquots were made and frozen down. To collect cells for flow cytometry following stimulation, cells were dislodged via pipetting (100 μL of PBS containing 0.5% BSA) and transferred to a 96-well V-bottom plate. Cells were spun down, decanted, and resuspended in 100 μL of PBS containing 1 μL of a dead cell stain (Invitrogen, L34955) for 30 minutes. Following staining, cells were washed twice before live-cell flow cytometry with cell surface fluorescence quenching unless otherwise specified. For confocal microscopy, cells were fixed with 4% paraformaldehyde and stained with 4′,6-diamidino-2-phenylindole (DAPI).

### BMM subset characterization via antibody staining

BMMs were collected and dead cells were stained. Following staining, samples were washed twice, fixed with 4% paraformaldehyde for 10 minutes at room temperature, then washed twice again. Washes were performed via centrifugation (500 *g* for 5 minutes at 4 °C) followed by resuspension with 200 μL of PBS containing 0.5% BSA. Fixed cells were stored at 4 °C overnight. The next day, cells were blocked with PBS containing 3% BSA and 1 μL of Fc Shield (Cytek Biosciences Inc., 70-0161-U100) for at least 1 hour. Once blocked, 1 μL at 100 μg mL^-1^ of anti-mouse MHC-II antibodies with Alexa Fluor® 488 (BioLegend, 107615), anti-mouse CD11c antibodies with Brilliant Violet 570 (BioLegend, 117331), and anti-mouse CD11b antibodies with Spark UV^TM^ 387 (BioLegend, 101291) were added. Staining was performed for at least 30 minutes prior to 2 washes. Stained cells were then fixed with 4% paraformaldehyde, washed twice, then permeabilized. Permeabilization was performed via a 36-minute incubation with 0.1% Tween 20 (Bioshop, TWN510.500) followed by a 15-minute incubation with 0.2% Tween 20. Following permeabilization, cells were washed once then blocked as described. All centrifugation steps after permeabilization were performed at 1,000 *g* for 8 minutes at 4 °C. After blocking, cells were stained with 100 μg mL^-1^ of anti-mouse IL-6 antibodies with phycoerythrin (BioLegend, 504503) for at least 30 minutes. Following staining, cells were washed 3 times. Fully stained cells were kept at 4 °C for at most 24 hours prior to analysis by flow cytometry. Compensation beads (Invitrogen, A10497) were prepared as per the manufacturer’s instructions using the same antibody concentrations (100 μg mL^-1^) and volumes (1 μL).

### CD11b knockdown and consequence on DNA origami uptake

Knockdowns were performed in 6-well plates. Differentiated BMMs were transferred from complete media to knockdown media consisting of Opti-MEM containing 75 pmol of siRNA (Qiagen, 1027415: Mm_Itgam_1, Mm_Itgam_5, and AllStars Negative Control) and 13.5 μL of Lipofectamine RNAiMAX (ThermoFisher, 13778100), and incubated for 6 hours. BMMs were then transferred to complete media without GM-CSF and cultured for a further 64 hours; at 40 hours, half of the media was replaced with fresh complete media without GM-CSF. Following the 64-hour culture, BMMs were transferred to stimulation media containing Cy5-labeled barrels and Brefeldin A, and incubated for 6 hours. BMMs were then harvested and stained as described.

## ACKNOWLEDGEMENTS

L.Y.T.C. acknowledges funding from the Natural Sciences and Engineering Research Council of Canada (NSERC) Discovery Grant (RGPIN-2020-05966) and the Canadian Institutes of Health Research (CIHR) Project Grant (PJT-192038). This project was also supported by the National Institutes of Health (R35GM125027). K.S. is a Foresight Institute Fellow. M.G.M acknowledges the Canadian Institutes of Health Research for the Vanier Scholarship. The authors would like to acknowledge the Flow Cytometry Facility in the Temerty Faculty of Medicine at the University of Toronto for their support and services. The authors would like to thank the Network Biology Collaborative Centre Advanced Imaging Facility (RRID: SCR_025389) at the Lunenfeld-Tanenbaum Research Institute for access to their facilities. The facility is supported by the Canada Foundation for Innovation and the Ontario Government.

## AUTHOR CONTRIBUTIONS

C.Y.T. and L.Y.T.C. designed the experiments. C.Y.T. executed all experiments and analyses. K.S. synthesized custom scaffolds. R.C.L. synthesized p7308 segments. M.G.M. acquired TEM images. K.K. acquired confocal images. S.D. and L.Y.T.C. participated in data interpretation and provided supervision. C.Y.T. and L.Y.T.C. wrote the manuscript with input from all authors.

## DATA AVAILABILITY

All data generated in this paper are available upon request.

## Notes

### Competing Interest Statement

The authors have declared no competing interest.

### Summary of Updates

Updated co-author name on title page of PDF from "Shawn Douglas" to "Shawn M. Douglas"

