## Supplementary Information for "DNA origami design controls intrinsic immunostimulatory activity"




**Supplementary Figures and Tables ... 1–33**

- Supplementary Fig. 1: TEM of DNA origami structures ... 1
- Supplementary Fig. 2: Stability in serum-free vs complete medium ... 2
- Supplementary Fig. 3: Per-mass dose response of barrels vs ODN1826 ... 3
- Supplementary Fig. 4: Endotoxin quantification ... 4
- Supplementary Fig. 5: IFN-β response to DNA origami ... 5
- Supplementary Fig. 6: Shape-dependent internalization kinetics ... 6
- Supplementary Fig. 7: Fluorescence quenching of Alexa Fluor® 488 ... 7
- Supplementary Fig. 8: CD11b expression in BMDCs by uptake/IL-6 status ... 8
- Supplementary Fig. 9: Effect of CD11b knockdown on DNA origami uptake ... 9
- Supplementary Fig. 10: ODN2088 suppression of IL-6 response to ODN1826 ... 10
- Supplementary Fig. 11: ODN2088 viability/uptake/IL-6 controls ... 11
- Supplementary Fig. 12: AGE of barrels coated at different N:P ratios and K10 blends ... 12
- Supplementary Fig. 13: AGE of barrels coated at up to 100% K10 blending ... 13
- Supplementary Fig. 14: TEM of barrels coated at up to 100% K10 blending ... 14
- Supplementary Fig. 15: Internalization of DNA origami coated at N:P = 0:1 or 1:1 ... 15
- Supplementary Fig. 16: Internalized/surface-bound barrels coated at N:P = 0:1 or 1:1 ... 16
- Supplementary Fig. 17: Uptake-normalized IL-6 of coated DNA origami ... 17
- Supplementary Fig. 18: Internalization of variably coated barrels ... 18
- Supplementary Fig. 19: AGE of barrels exposed to UV-A or UV-C ... 19
- Supplementary Fig. 20: Heat-resistance of barrels exposed to UV-A ... 20
- Supplementary Fig. 21: Stability of UV-A exposed barrels in SFM+ ... 21
- Supplementary Fig. 22: Effect of UV-A on IL-6 response to barrels ... 22
- Supplementary Fig. 23: Effect of transfection on IL-6 and IFN-β response to barrels ... 23
- Supplementary Fig. 24: Suppression of IFN-β by TDI-6570 of transfected barrels ... 24
- Supplementary Fig. 25: Viability, uptake, and transfection controls for TDI-6570 ... 25
- Supplementary Fig. 26: Folding and purification of 42-helix bundles (42HB) ... 26
- Supplementary Fig. 27: UV-exposure and heat resistance of 42HB ... 27
- Supplementary Fig. 28: IL-6 response to p7308 segments ... 28
- Supplementary Fig. 29: Correlation between IL-6 and CpG for p7308 subsequences ... 29
- Supplementary Table 1: Literature-derived motifs for IL-6 correlation analysis ... 30
- Supplementary Fig. 30: Correlation between IL-6 and general motifs for p7308 subsequences ... 31
- Supplementary Fig. 31: Synthesis and purification of 6HB folded from custom scaffolds ... 32
- Supplementary Fig. 32: TEM of 6HBs folded from custom scaffolds ... 33

**Supplementary References ... 34**

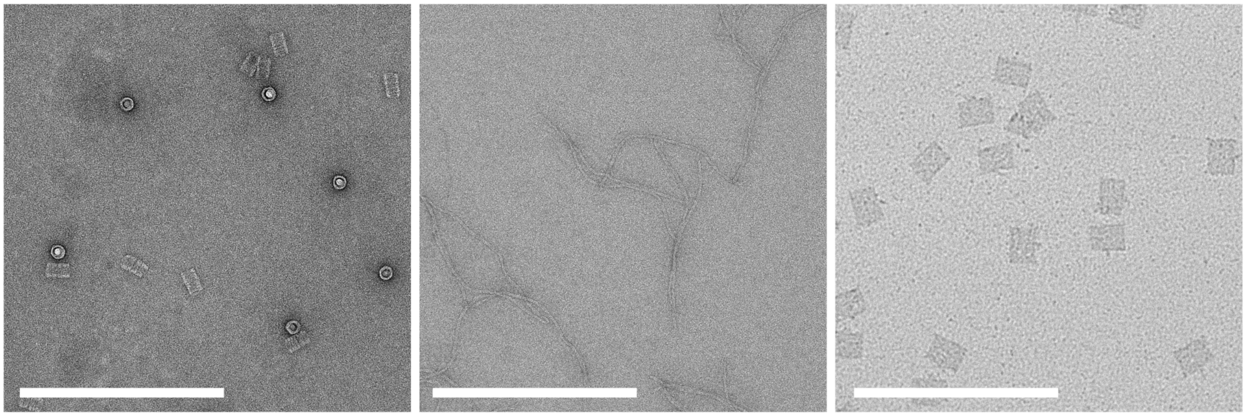

**Supplementary Figure 1.** Transmission electron micrographs of DNA origami structures. Representative TEM images of DNA origami barrels (left), rods (middle) and grids (right). Scale bars are 500 nm.

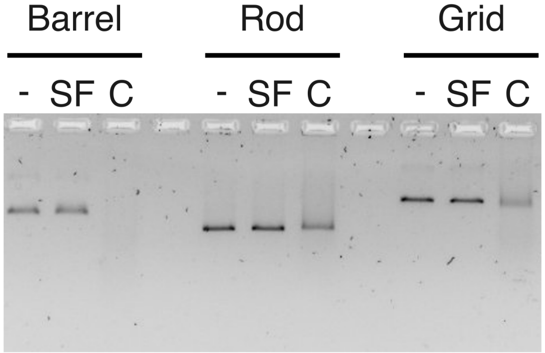


**Supplementary Figure 2.** DNA origami structures are stable in serum-free but not complete medium. DNA origami barrels, rods and grids remained intact after 6 hours at 37 °C in SFM+ (SF), whereas all three were at least partially digested in complete medium (C) under the same conditions. ‘–’, incubation in folding buffer.

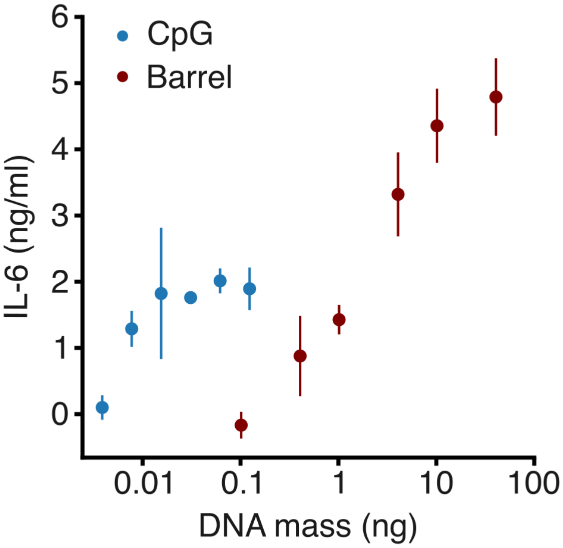


**Supplementary Figure 3.** DNA origami barrels are ~100-fold less immunogenic than CpG adjuvant on a per-mass basis. IL-6 secretion by bone marrow-derived myeloid cells (BMMs) incubated with the indicated mass doses of ODN1826 or DNA origami barrels for 6 hours in serum-free RPMI-1640 (ATCC modification) supplemented with 6 mM $MgCl_2$ (SFM+).

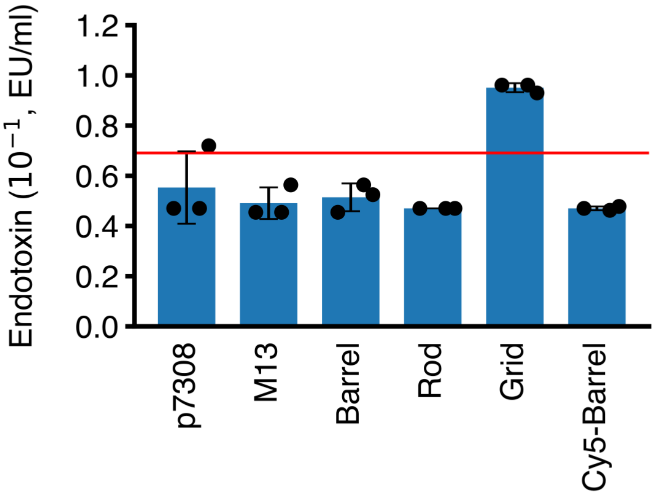


**Supplementary Figure 4.** DNA origami preparations are essentially endotoxin-free. Endotoxin content of DNA origami structures and scaffolds after endotoxin removal, quantified by chromogenic LAL assay; all preparations contained < 0.1 EU $mL^{-1}$. Red line, limit of detection. M13, the 7,249-nt M13mp18 bacteriophage genome; Cy5-barrel, barrels functionalized with Cy5.

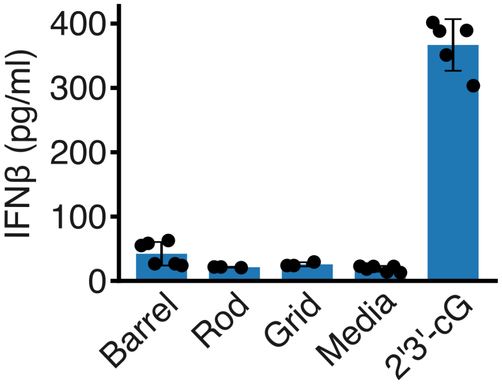


**Supplementary Figure 5.** DNA origami structures do not induce type I interferons. IFN-β secretion by BMMs after 6 hours of incubation with 1 nM DNA origami barrels, rods or grids in SFM+. ‘Media’ refers to BMMs in SFM+ alone; ‘2′3′-cG’ refers to 2′3′-cGAMP (positive control for IFN-β induction).

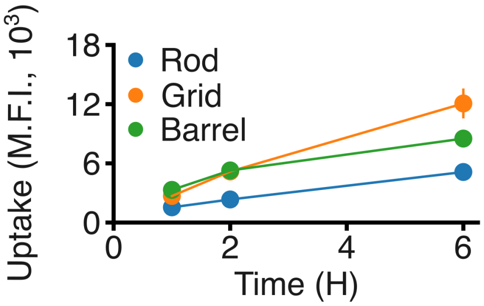


**Supplementary Figure 6.** Cellular uptake of DNA origami is shape-dependent. Internalization of fluorescently labeled barrels, rods and grids by BMMs over 6 hours, measured by flow cytometry. Surface-bound signal was quenched to quantify internalized structures only.

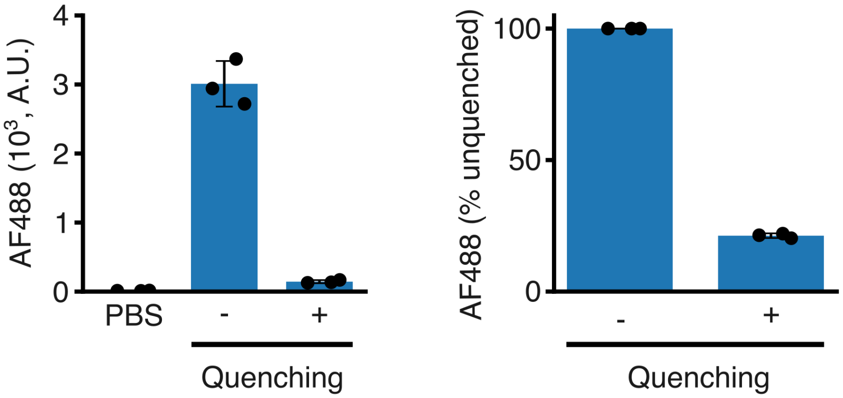


**Supplementary Figure 7.** Trypan Blue and potassium iodide quench Alexa Fluor® 488 (AF488) fluorescence. Trypan Blue with 150 mM potassium iodide quenched AF488. (Left) Fluorescence from 6 nM free AF488-conjugated anti-handles – the expected AF488 content of 1 nM DNA origami – was reduced by ~95% upon quenching (microplate reader). (Right) Surface-bound fluorescence from BMMs decorated with AF488 anti-handle-labeled barrels was reduced by ~80% upon quenching (flow cytometry). BMMs were pre-chilled on ice for 10 min, then incubated with AF488-labeled barrels for 1 h on ice before harvesting.

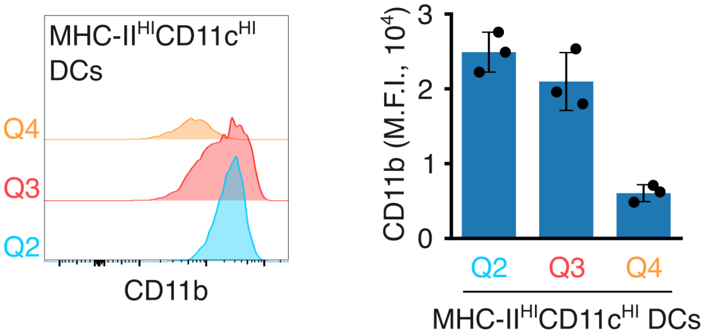


**Supplementary Figure 8.** CD11b expression correlates with barrel uptake in dendritic cells. CD11b expression in $CD11c^{HI}MHC-II^{HI}$ dendritic cells (DCs) within BMM cultures, stratified by uptake and IL-6 production. (Left) Representative histograms for barrel-negative DCs (Q4), barrel-positive IL-6-negative DCs (Q3), and barrel-positive IL-6-positive DCs (Q2). (Right) Corresponding CD11b mean fluorescence intensity (M.F.I.).

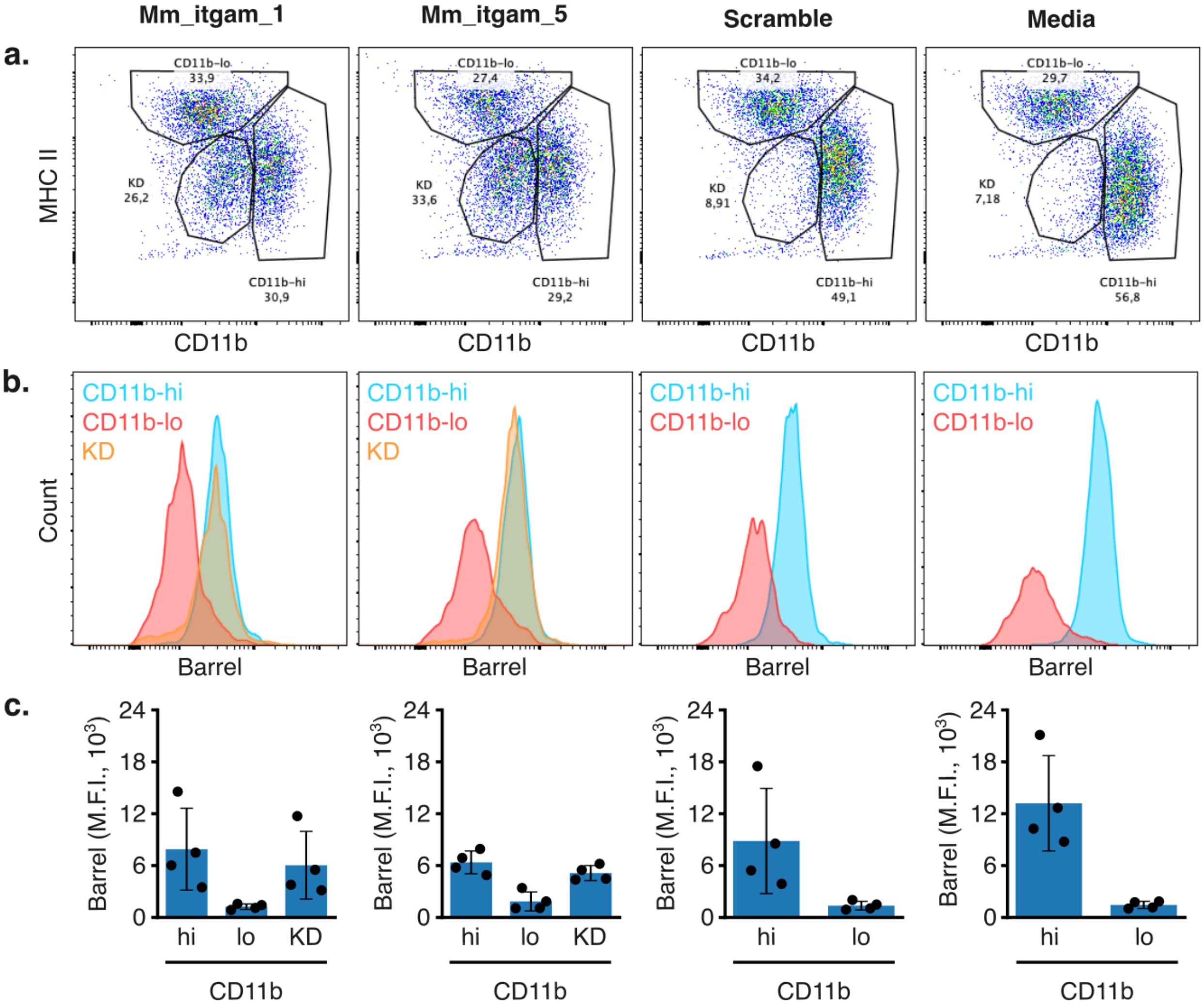


**Supplementary Figure 9.** Effect of CD11b knockdown (KD) on DNA origami barrel uptake. **a,** The CD11b KD population within BMMs can be identified based on CD11b and MHC-II. Mm_Itgam_1 and Mm_Itgam_5 are siRNA targeting different regions of the CD11b mRNA. Scramble is a negative siRNA control. Media is a condition where no siRNA was introduced. **b,** Barrel uptake for each gated population in (**a**). Barrel uptake in BMMs with CD11b KD is equivalent to that of BMMs with high CD11b expression. **c,** Mean fluorescence quantification of barrel internalization in (**b**). “hi” refers to the CD11b-hi population. “lo” refers to the CD11b-lo population. “KD” refers to the KD population. Data are mean ± standard deviation of n = 3 biological replicates.

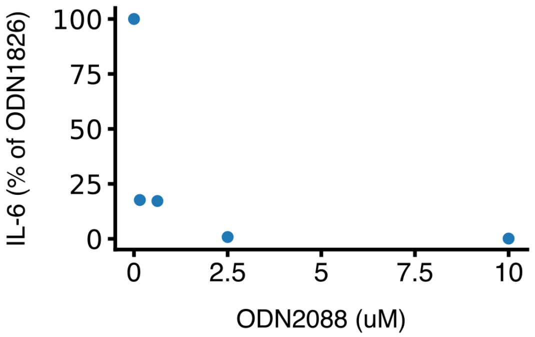


**Supplementary Figure 10.** The TLR9 antagonist ODN2088 abolishes IL-6 induction by CpG adjuvant. IL-6 production by BMMs stimulated with ODN1826 was fully suppressed by ODN2088.

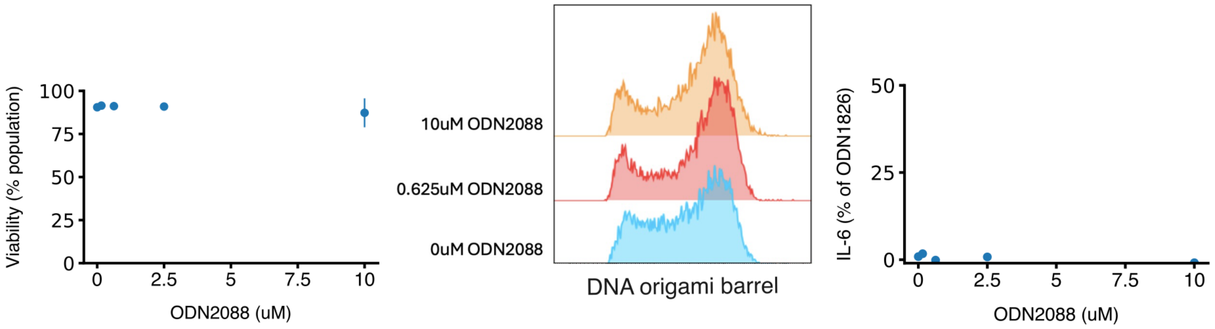


**Supplementary Figure 11.** ODN2088 does not affect viability, uptake or baseline IL-6. ODN2088 had no effect on BMM viability (left) or uptake of Cy5-labeled DNA origami barrels (middle), and did not induce IL-6 on its own (right).

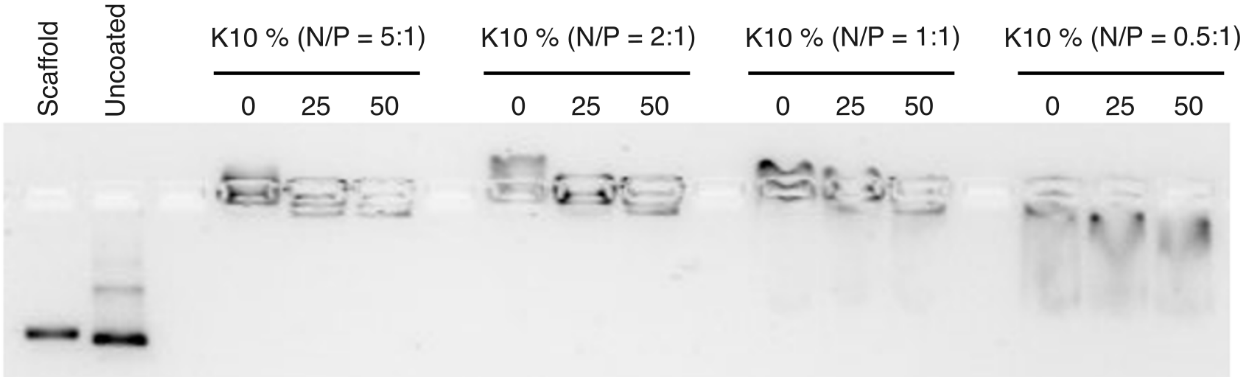


**Supplementary Figure 12.** N:P ratio and K10 blending tune the surface coating of DNA origami barrels. Coating was assessed by agarose gel electrophoresis (AGE); greater coating produced increased charge neutralization and reduced electrophoretic mobility.

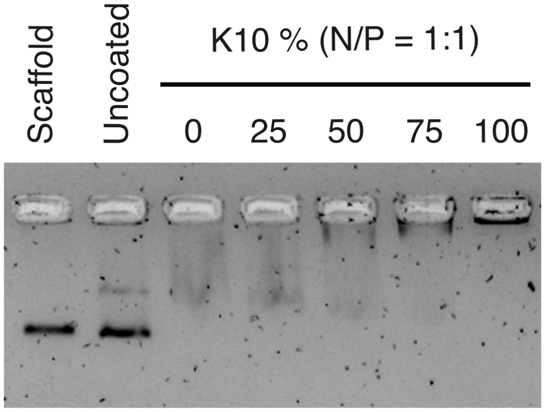


**Supplementary Figure 13.** K10 blending above 50% greatly reduces electrophoretic mobility. Increasing the K10 fraction above 50% caused a marked loss of electrophoretic mobility by AGE, consistent with aggregation.[1]

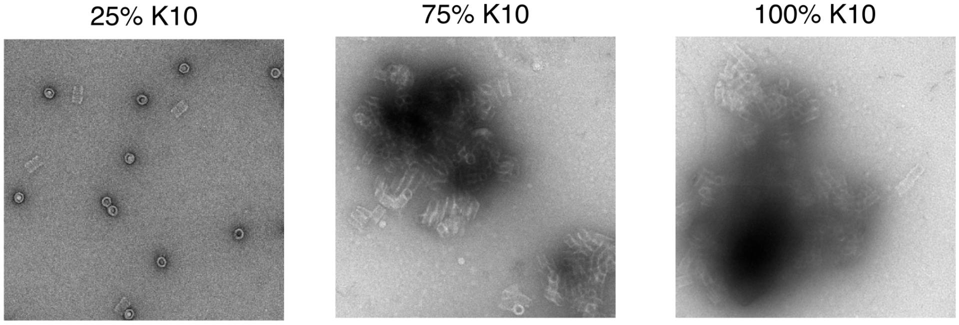



**Supplementary Figure 14.** K10 blending above 75% induces aggregation. TEM micrographs confirm that increasing the K10 fraction to 75% or higher causes barrel aggregation.

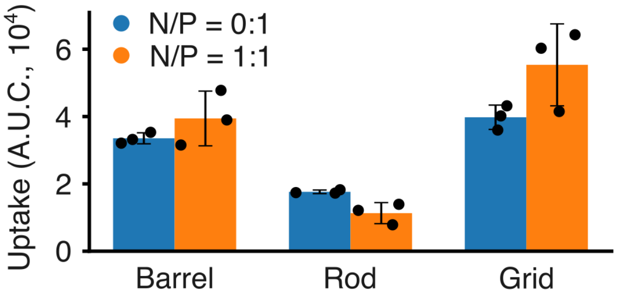


**Supplementary Figure 15.** K10-PEG coating does not alter DNA origami internalization. Internalization of barrels, rods and grids by BMMs was unaffected by K10-PEG at N:P = 1:1. Uptake was quantified as the area under the internalization-time curve (A.U.C.) by flow cytometry, with surface-bound signal quenched to isolate internalized structures.

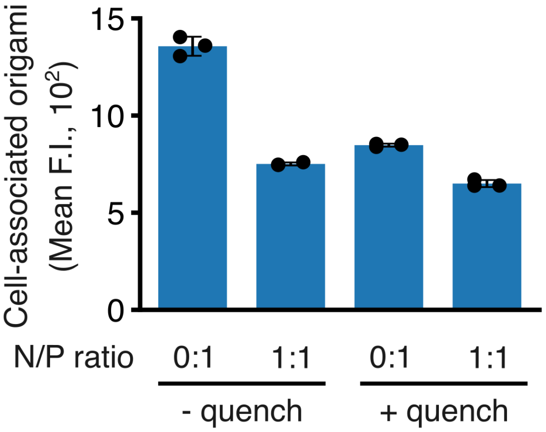


**Supplementary Figure 16.** K10-PEG suppresses surface binding but not internalization of barrels. Mean fluorescence intensity (M.F.I.) of BMM-associated barrels after 6 hours in SFM+ at 37 °C, measured by flow cytometry with or without surface-fluorescence quenching.

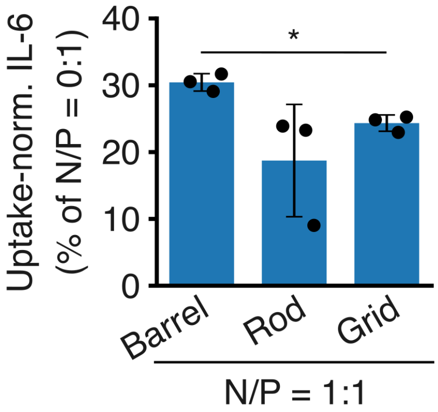


**Supplementary Figure 17.** Uptake only partially accounts for coating-dependent differences in IL-6. IL-6 (pg $mL^{-1}$) was normalized to uptake (A.U.C.) for each shape, with and without coating, and expressed as a percentage of the IL-6 produced by uncoated DNA origami.

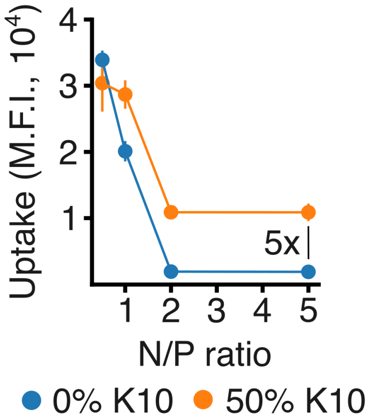


**Supplementary Figure 18.** A 50% K10 blend restores internalization of coated barrels by ~5-fold. Barrels with a 50% K10-blended coating showed ~5-fold higher internalization than unblended coatings at N:P $\geq$ 2:1. BMMs were incubated with Alexa Fluor® 488-labeled barrels for 6 hours in SFM+ at 37 °C; internalized signal was isolated by surface quenching and quantified by flow cytometry.

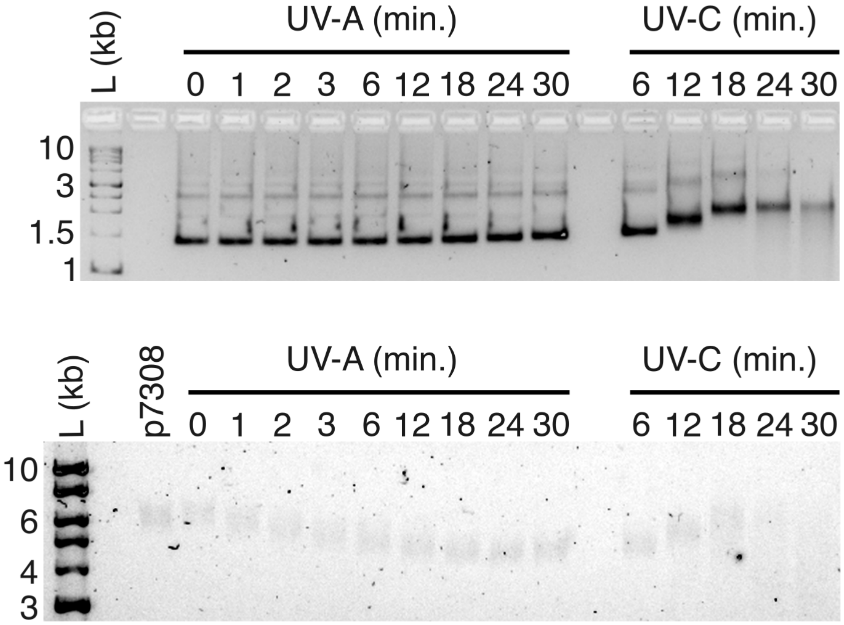


**Supplementary Figure 19.** UV-A produces non-destructive modifications whereas UV-C degrades DNA origami. (Top) Native AGE; chemical modifications are reflected by altered band mobility and loss of integrity by band smearing. UV-A increased mobility without smearing, consistent with partial crosslinking and retention of structure. UV-C caused both mobility shifts and extensive smearing. (Bottom) Denaturing AGE showing the effect of UV on the scaffold. Denaturing gels (0.5% agarose, no $MgCl_2$) were run at 65 V for 3.5 h at room temperature in $MgCl_2$-free running buffer. Samples were mixed 1:1.5 (v/v) with denaturing loading dye (95% formamide, 5% glycerol, trace Orange G) and held at 65 °C for ≥ 5 min before loading.

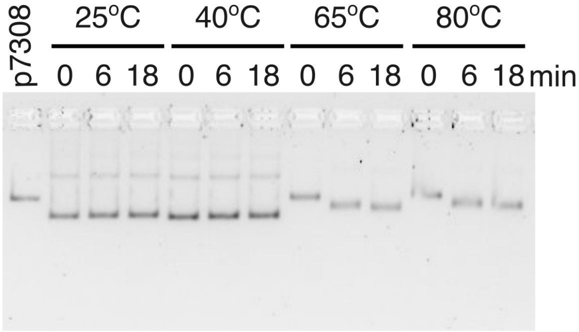


**Supplementary Figure 20.** UV-A exposure improves the thermal stability of DNA origami barrels. Barrels exposed to UV-A for 0, 6 or 18 min were held at 25, 40, 65 or 80 °C for 30 min and analyzed immediately by native AGE.

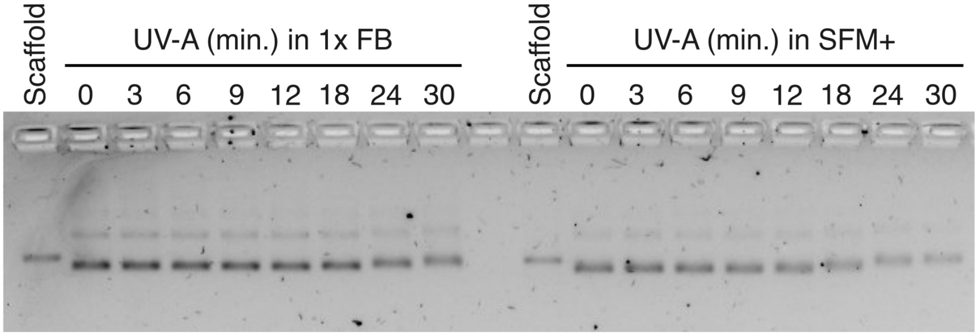


**Supplementary Figure 21.** UV-A-exposed barrels remain stable in serum-free medium. Barrels exposed to UV-A for the indicated times were diluted 10-fold into SFM+ or folding buffer (FB) and held at 37 °C for 6 hours before AGE.

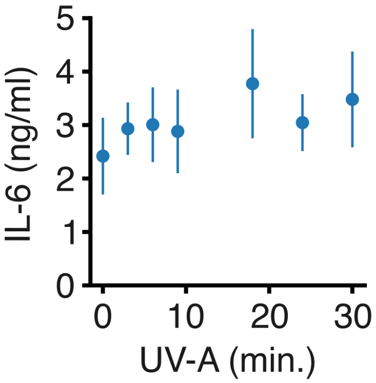


**Supplementary Figure 22.** UV-A exposure does not significantly affect IL-6 induction by barrels. IL-6 production by BMMs in response to UV-A-exposed barrels.

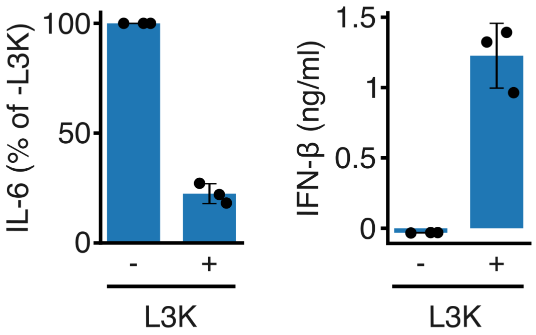


**Supplementary Figure 23.** Transfection redirects the response from IL-6 to IFN-β. Lipofectamine 3000 (L3K) transfection of barrels suppressed IL-6 (left) and induced IFN-β (right) in BMMs.

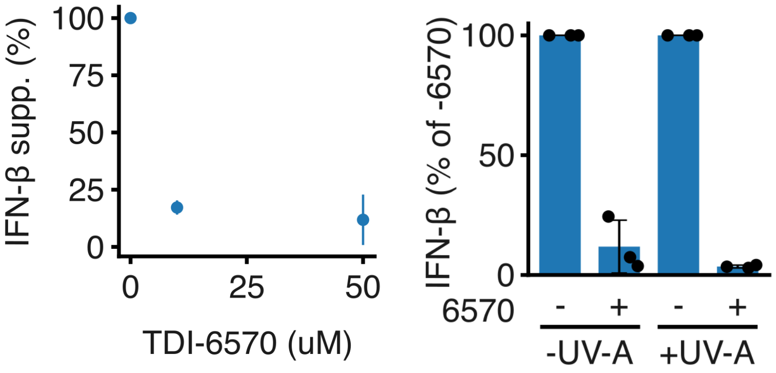


**Supplementary Figure 24.** IFN-β induction by transfected barrels is cGAS-dependent. Barrels were co-transfected with the cGAS inhibitor TDI-6570; IFN-β in supernatants was quantified after 6 hours of incubation with BMMs (left). Barrels ± 18 min UV-A were co-transfected with or without TDI-6570 (6570); IFN-β from supernatants was measured after 6 hours of incubation with BMMs (right).

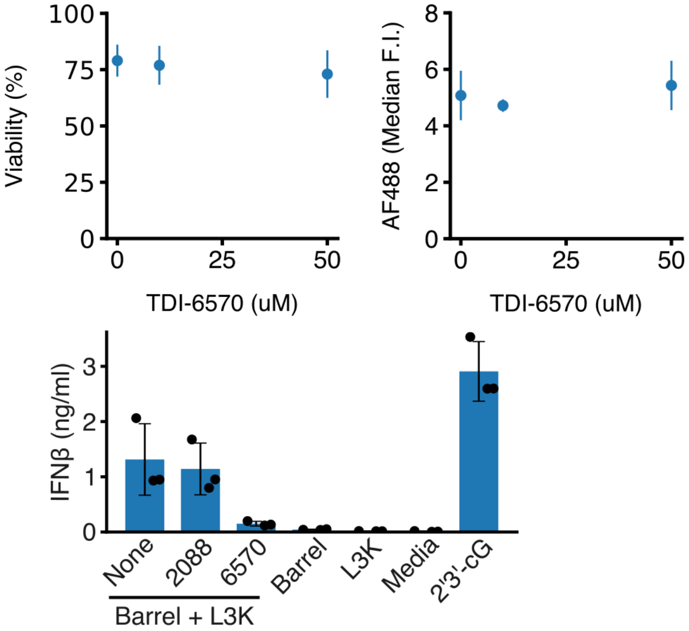


**Supplementary Figure 25.** Controls for TDI-6570 and the role of TLR9 in the IFN-β response to transfected barrels. Co-transfection with TDI-6570 did not affect viability (top left) or barrel uptake (top right). IFN-β production by transfected barrels was independent of TLR9, and transfection reagent alone (Lipofectamine 3000, L3K) did not induce IFN-β (bottom). 2088, ODN2088 (TLR9 antagonist); 6570, TDI-6570 (cGAS inhibitor); 2′3′-cG, 2′3′-cGAMP (cGAS agonist).

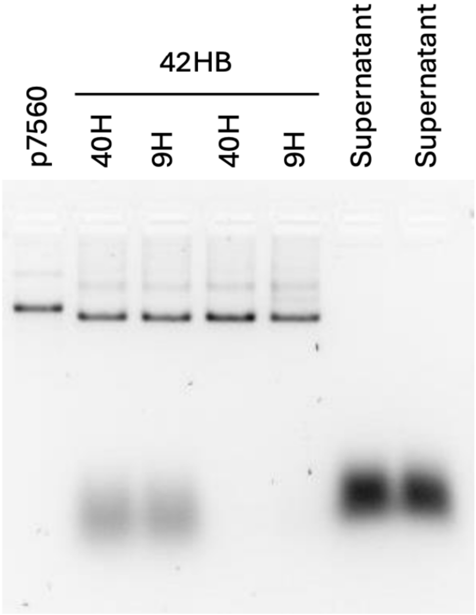


**Supplementary Figure 26.** Folding and purification of 42-helix bundles. 42-helix bundles (42HB) were folded from the p7560 scaffold using two temperature-ramp protocols (9H, 9-hour fold; 40H, 40-hour fold); the 40-hour protocol was used for all downstream preparations. Folding was confirmed by the shift in electrophoretic mobility, and purification by depletion of the excess-staple band into the supernatant.

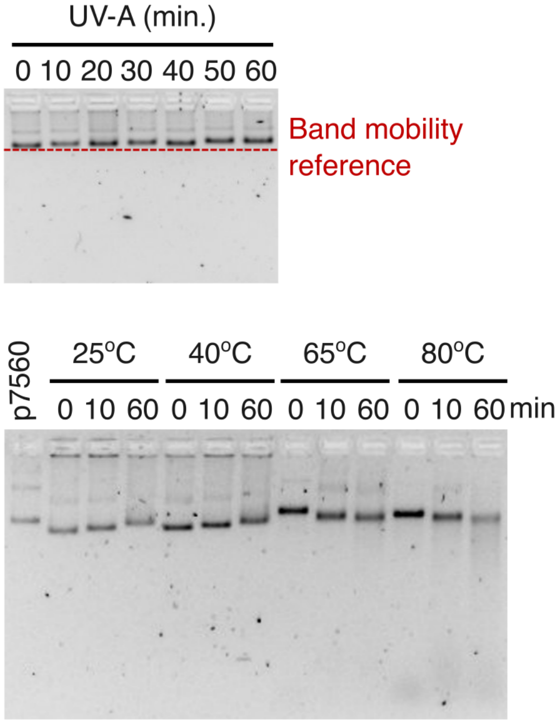


**Supplementary Figure 27.** UV-A stabilizes and thermally protects 42-helix bundles (42HB). Up to 60 min of UV-A was required to saturate chemical modifications to the 42HB (top), and increasing UV-A exposure improved heat resistance (bottom).

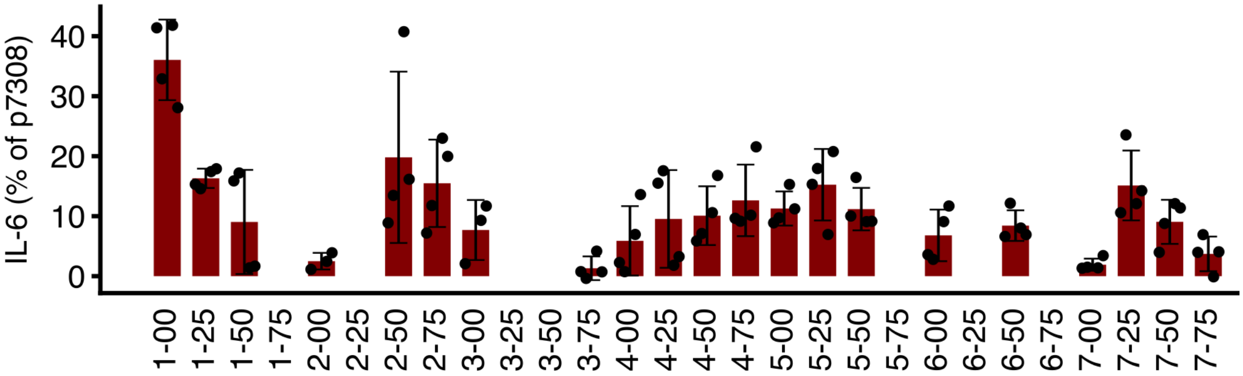


**Supplementary Figure 28.** IL-6 response to individual p7308 scaffold segments. IL-6 induced by each ~1,000-nt p7308 segment (each given a unique identifier, e.g. 1-00), expressed as a percentage of the IL-6 response to full-length p7308. Segments that were not isolated lack data points (1-75, 2-25, 3-25, 3-50, 5-75, 6-25 and 6-75).

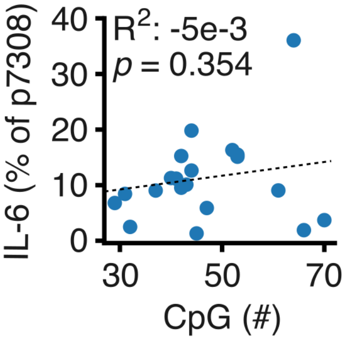


**Supplementary Figure 29.** Correlation between CpG count and IL-6 response to ~1,000 nt sequences isolated from the p7308 scaffold.

**Supplementary Table 1.** List of inflammatory and immune-inhibitory motifs reported in literature that were used for correlation analysis against the IL-6 response to sub-sequences of the p7308 scaffold.

| Sequence | Motif Classification | Literature Reference |
| --- | --- | --- |
| GACGTT | Inflammatory | [2] |
| AACGTT | Inflammatory | [3] |
| GACGTC | Inflammatory | [3] |
| AGCGCT | Inflammatory | [3] |
| ATCGAT | Inflammatory | [3] |
| CGATCG | Inflammatory | [3] |
| CGTACG | Inflammatory | [3] |
| TCGCGA | Inflammatory | [3] |
| GTCGTT | Inflammatory | [2] |
| GCGGCG | Inhibitory | [4] |
| GGCGGC | Inhibitory | [4] |
| GCCGCC | Inhibitory | [4] |
| CGCCGC | Inhibitory | [4] |
| GGGGG | Inhibitory | [5] |

Note: GCGCGC and CGCGCG were removed from analysis as they have been reported to possess both inflammatory and immune-inhibitory properties.

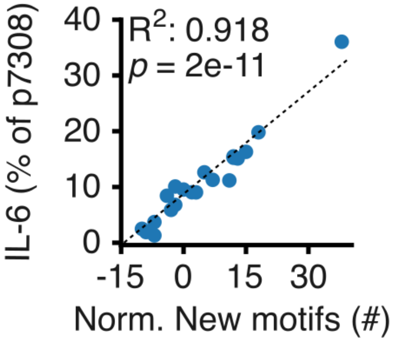


**Supplementary Figure 30.** Correlation between the 20 motifs identified via randomized Lasso with stability selection and IL-6 response to ~1,000 nt sequences isolated from the p7308 scaffold. Norm. New motifs represents the difference in count between the 10 positively-correlating motifs and the 10 negatively-correlating motifs for each subsequence.

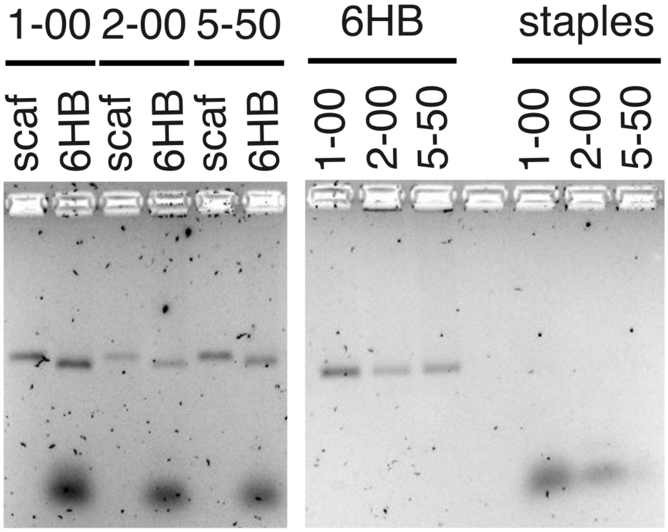


**Supplementary Figure 31.** (Left) 6-helix bundle (6HB) synthesis using each custom scaffold. (Right) Purification of folded 6-helix bundles of each custom scaffold from excess staples.

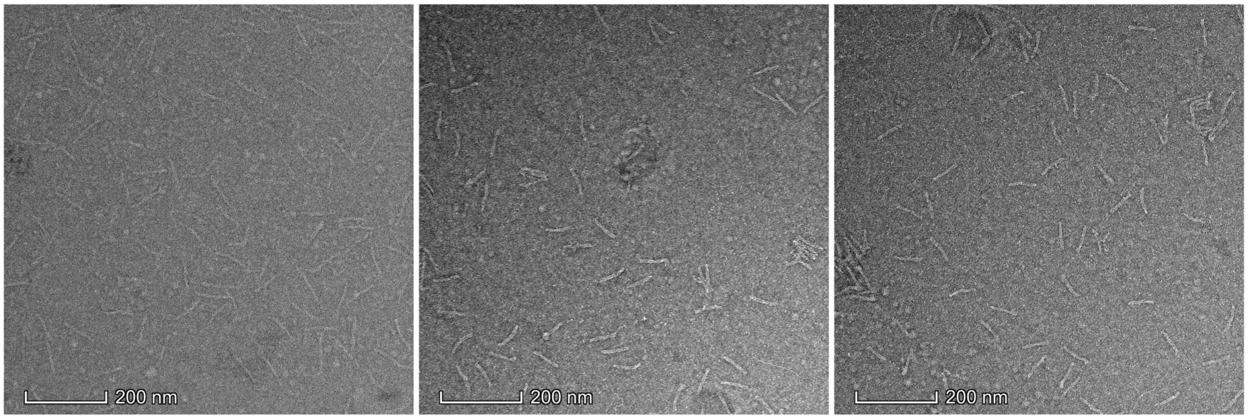


**Supplementary Figure 32.** 6-helix bundles synthesized from either the 1-00 (left), 5-50 (middle), or 2-00 (right) custom scaffold.
